# Localizing and labeling contamination in electron micrographs with cryoFILTER

**DOI:** 10.64898/2026.11.25.768936

**Authors:** Robert C. Miller, Joseph H. Davis

## Abstract

Single-particle cryoEM is increasingly applied to compositionally complex, coarsely purified samples, whose micrographs often contain contaminants, including crystalline ice, aggregates, grid support material, and residual ethane. This contamination is spatially localized, occupying only part of an otherwise usable image such that rejecting whole micrographs would discard usable particles along with the contaminant. As data collection and processing grow more automated with less manual curation, this contamination becomes a greater liability, with contaminant-associated picks entering the particle stack and negatively impacting 3D refinement. These observations have motivated the development of tools to exclude contaminated regions of the image from analysis. Here we present cryoFILTER (<u>F</u>ourier-Informed <u>L</u>earning with <u>T</u>ransformers for <u>E</u>xcluding contaminated <u>R</u>egions), a framework for spatially selective micrograph curation that combines information from real-space images with local Fourier-space features and broader spatial context. Across held-out datasets, we find that these representations are highly complementary, distinguishing contamination from particle-bearing ice more accurately than isolated real-space or Fourier-space representations alone. Applying cryoFILTER to representative datasets removes contaminant-associated picks that classification does not reliably reject, while preserving nearby usable particles. This filtering yields more isotropic and interpretable reconstructions, more reproducible 2D classification, and, in an *E. coli* lysate, improved recovery of distinct ribosomal states. We additionally developed a lightweight classifier that assigns each detected contaminant region to its likely physical source, which we envision will aid in assessing the relative merits of different grid preparation and data collection approaches. Given its speed and interpretability, we anticipate that cryoFILTER will help establish localized curation as an upstream component of cryoEM structure determination, connecting specimen quality, particle selection, and data acquisition.

## INTRODUCTION

In any cryoEM dataset, useful particle images coexist with crystalline ice, aggregates, residual ethane, grid support material, or other non-particle signal. Historically, such contamination was managed during downstream processing because single-particle workflows were commonly directed toward a single, well-defined structure, allowing classification to aggressively enrich the desired population even at the cost of discarding additional usable particles (Cheng *et al*. 2015; Sigworth 2016; Wu and Lander 2020). However, single-particle cryoEM is increasingly applied to compositionally heterogeneous and partially purified specimens, where the structural target may include many compositionally or conformationally distinct particle classes rather than a single well-defined species (Sun *et al*. 2023; Ghanbarpour *et al*. 2024; Shen *et al*. 2025; May *et al*. 2026; Kinman *et al*. 2026). In these datasets, curation must preserve multiple potentially informative particle populations while excluding diverse forms of contaminants. As data collection has become increasingly automated (Li *et al*. 2020; Bouvette *et al*. 2022; Fan *et al*. 2024), accomplishing this efficiently has become an important determinant of downstream data quality (Xu and Ando 2024; He and Bartesaghi 2026).

As a further challenge, contamination is often spatially restricted within otherwise usable micrographs (Sanchez-Garcia *et al*. 2020; Eldar *et al*. 2022). Edges of imaging holes, crystalline ice, aggregates, or support-associated features may occupy only part of an image while adjacent regions are suitable for particle picking. Whole-micrograph rejection therefore sacrifices usable particles, whereas retaining the image without local curation allows contaminant-associated picks to enter the particle stack where they can survive downstream particle classification (Sanchez-Garcia *et al*. 2020) and compromise 3D reconstruction quality (Sorzano *et al*. 2022).

Existing approaches have established that automated micrograph curation can be learned from cryoEM images. MicrographCleaner (Sanchez-Garcia *et al*. 2020), for example, applied a U-Net-based convolutional neural network (CNN) to segment contamination directly from real-space micrographs, providing a local alternative to whole-image rejection. Miffi (Xu and Ando 2024) and prismPYP (He and Bartesaghi 2026) showed that Fourier-space information can improve recognition of defects such as crystalline ice, whose ordered signal may be weak or ambiguous in the real-space image. Together, these studies suggest that contamination filtering efficacy is, in part, a function of representation. Some contaminants are defined primarily by morphology, boundaries, or texture in real space, whereas others are more readily distinguished by ordered, anisotropic, or band-limited signal in Fourier space.

Here, we introduce cryoFILTER, a tool that integrates and extends established methods of contamination detection and micrograph curation. CryoFILTER combines real-space image information with Fourier-space-derived features in a local segmentation framework, allowing both morphological features and spectral signatures to contribute to the predicted contamination mask. Because the interpretation of local signals can depend on their spatial context in the micrograph, cryoFILTER also incorporates an attention mechanism (Vaswani *et al*. 2017) within the segmentation network to help the model use this larger spatial context.

We evaluated cryoFILTER’s efficacy in contamination mask prediction and its impact on downstream single-particle analysis. On held-out annotated micrographs, cryoFILTER improved local filtering according to a wide array of standard segmentation metrics. In heterogeneous cryoEM datasets, these masks improved the particle populations carried into reconstruction, enabling improved 2D classification, more interpretable 3D density maps, more robust recovery of distinct structural classes, and reduced propagation of contaminant signal into reconstructed maps. We extended the framework beyond binary exclusion by assigning detected contamination to physical subtypes, converting local masks into readouts of contamination source that should aid optimization of grid preparation and data acquisition schemes. For incorporation into existing cryoEM workflows, cryoFILTER supports particle filtering through STAR files for RELION (Scheres 2012) and other compatible processing suites, as well as direct integration with cryoSPARC (Punjani *et al*. 2017).

## RESULTS

### CryoFILTER combines spectral decomposition and attention in a patch-based segmentation architecture

CryoFILTER was designed to segment contamination directly from micrographs by combining real- and Fourier-space information derived from patches spanning the micrograph (**Figure 1**). The model uses a U-Net encoder–decoder architecture, with each input patch represented by a normalized real-space micrograph and four power spectral density (PSD) channels (see Methods), trained using micrographs bearing expert-curated masks defining regions of contamination (Sanchez-Garcia *et al*. 2020). With this architecture, we hypothesized that the encoder would have access to the morphology of contaminants from the real-space patch, which we expected to capture borders, aggregates, carbon, and amorphous material like ethane. We additionally expected the PSD channels to emphasize spectral signatures associated with carbon grid supports or crystalline ice (Xu and Ando 2024; He and Bartesaghi 2026) (**Figure 1, Supplementary Figures 1-2**). Because the significance of these features can also depend on how they are arranged across the patch, we implemented self-attention (Vaswani *et al*. 2017) at the U-Net bottleneck. At this stage the feature map is small enough that each region of the patch can be compared with every other region, letting the model relate contamination features that are far apart before the decoder produces a per-patch map of contamination probability.

**Figure 1.**
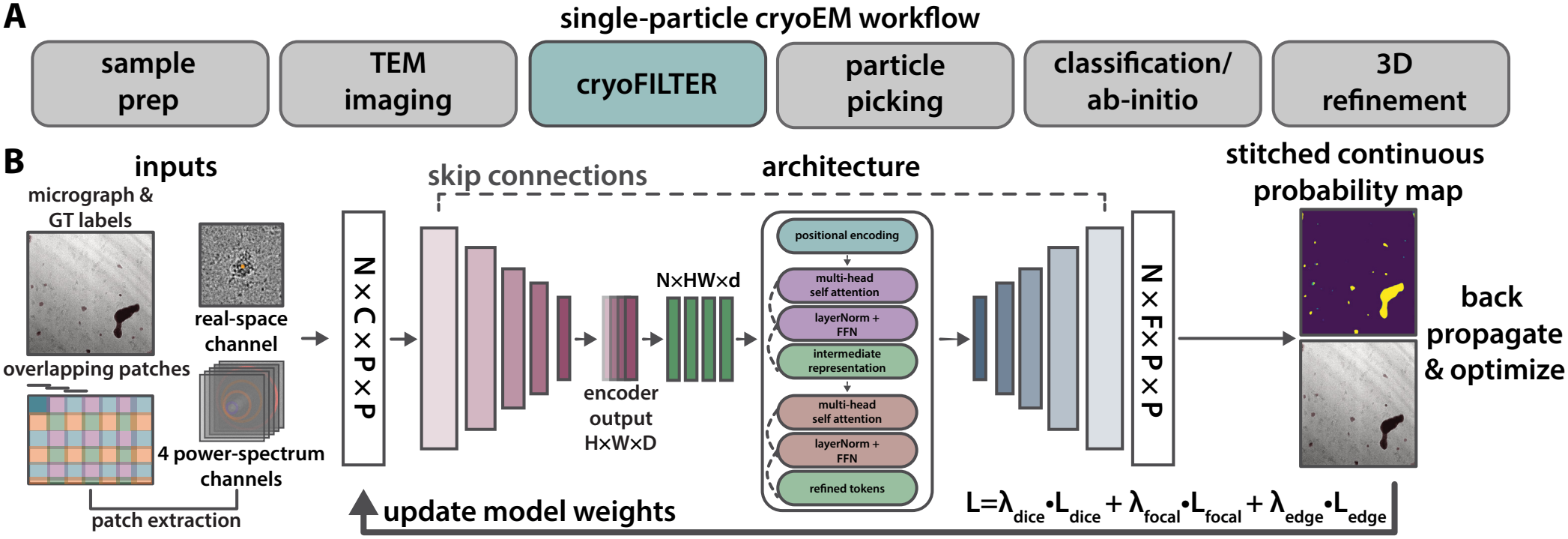
cryoFILTER architecture for Fourier-informed contamination segmentation. **(A)** Schematic of the single-particle cryoEM workflow, with standard processing steps in gray and cryoFILTER in blue. **(B)** Schematic of the cryoFILTER model architecture, highlighting information flow during training. Micrographs are divided into overlapping patches comprising a normalized real-space channel and four Fourier-band power spectral density channels. Patches are processed by a U-Net–based architecture with a transformer self-attention bottleneck and skip connections between corresponding encoder and decoder levels. Patch-level predictions are compared against ground-truth contamination masks using the indicated composite loss function, and model weights are updated by backpropagation. Predictions from overlapping patches are stitched into a continuous contamination probability map, depicted at right. Tensor dimensions: N, patches per batch; C, input channels (5); P, patch size (px); H × W, encoder output spatial size; D, encoder output channels; d, token embedding dimension; F, output channels (1, contamination probability). Loss (L) terms and weights (λ) are described in Methods.

### Fourier band incorporation improves discrimination, attention improves spatial coherence

To assess the impact of incorporating PSD channels and attention in cryoFILTER, we analyzed models where the PSD and attention mechanisms were removed from the architecture and trained under identical conditions. These ablation studies revealed distinct contributions of the spectral input representation and bottleneck attention module to the learned contamination probability maps. Specifically, in representative held-out micrographs, the full model produced coherent predictions, with sharply delineated contaminated regions and low predicted contamination probability over clean, particle-rich areas (**Figure 2, Supplementary Figure 3-4**). Removing the PSD channels selectively reduced detection of contamination with strong spectral features, including crystalline ice or aggregate, consistent with these features being weakly represented in real-space alone. In contrast, removal of bottleneck self-attention produced a distinct failure mode where local contaminated regions were detected but the probability maps were less spatially organized, with poorly localized contamination probability extending into regions without evident contamination (**Figure 2, Supplementary Figure 4**).

**Figure 2.**
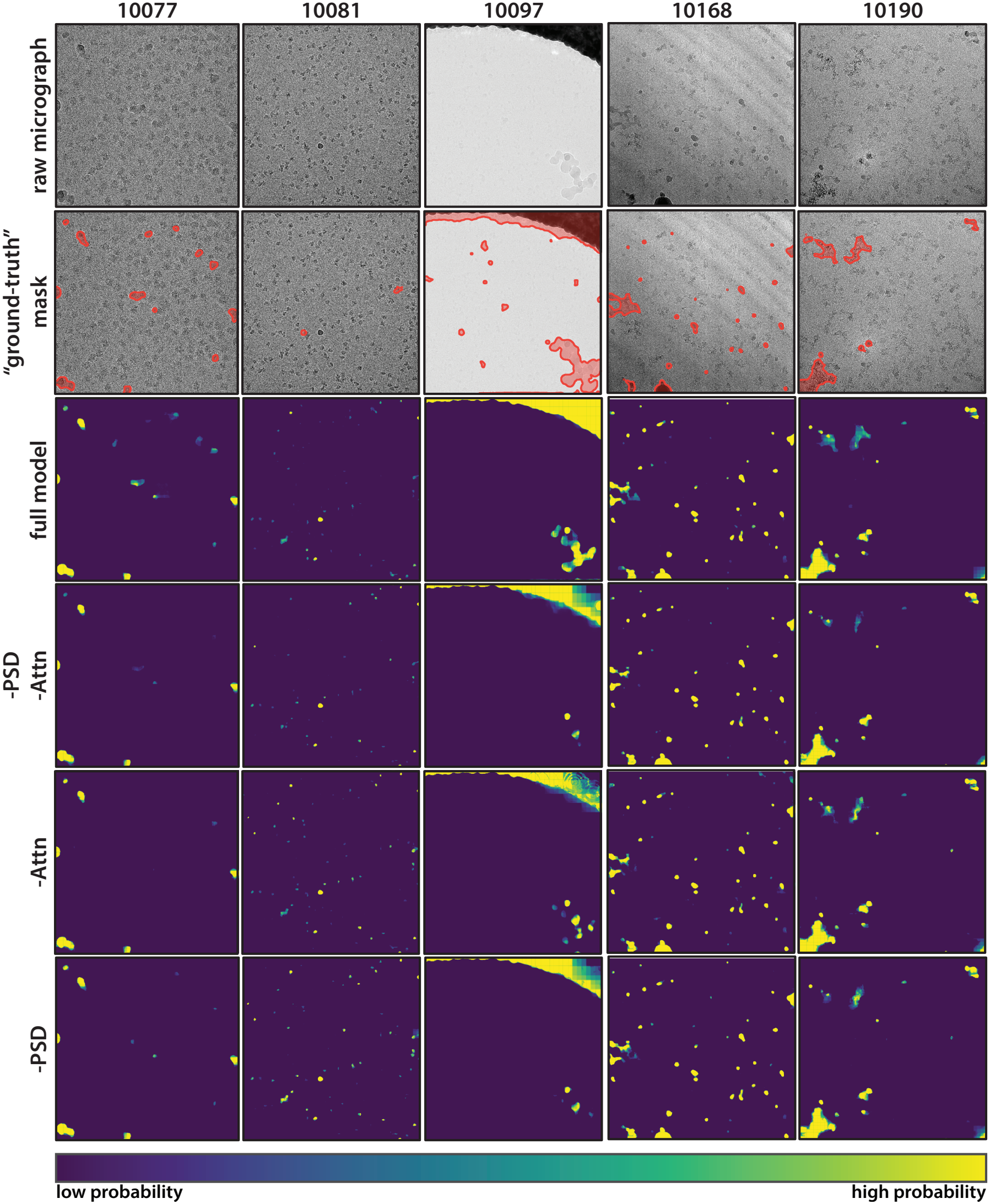
PSD features and attention produce conservative, spatially coherent contamination maps on held-out micrographs. Representative contamination-probability maps from held-out EMPIAR datasets. Each column shows one motion-corrected micrograph (top row), with the ground-truth contamination mask overlaid (second row). The remaining rows display predicted contamination probability, P(bad), for the full model (third row) and models with ablations of the PSD inputs (−PSD), the attention mechanism (−Attn), or both (−PSD/−Attn). Probability maps were reconstructed from overlapping patch-level predictions using the full-micrograph stitching procedure (see Methods).

To quantitatively assess how these ablations impacted segmentation performance, we compared the same four models on a held-out validation set comprising 172 micrographs from six EMPIAR datasets, evaluating each model using standard segmentation performance metrics, as well as evaluating the models at a high (∼95%) precision threshold, which emphasizes contamination recall while strongly constraining false annotation of contaminants - a regime we foresee will most closely map to how users will apply cryoFILTER to their datasets (**Supplementary Figure 5**). These analyses showed that Fourier-domain input provided the dominant gain in contamination recovery, whereas bottleneck attention primarily improved spatial organization of the predicted masks. Notably, analysis of the single vs. dual ablations revealed interdependencies in the use of PSD features and the attention mechanism, further highlighting the value of incorporating both.

### Direct micrograph filtering improves reconstruction of a contaminated specimen

We next asked whether contamination segmentation at the micrograph level improves downstream structure determination. To answer this question, we applied cryoFILTER to a single-particle cryoEM dataset of the influenza hemagglutinin trimer (HAt) comprising 1,549 micrographs from EMPIAR-10532 (Tan and Rubinstein 2020). Predicted contamination masks were used to exclude particle picks within 150 Å of contaminated regions, removing 237,887 of 492,499 initial picks. 2D class averages from retained and excluded particles showed that filtering selectively removed contaminant-associated picks, rather than broadly depleting particles from clean regions of the micrographs (**Figure 3A–C, Supplementary Figures 6-7**). The positive effect of filtering was apparent from direct 3D refinement (*i.e*., without particle curation through 2D classification or other means), as refinement of the filtered stack produced a more interpretable reconstruction than the unfiltered stack, with qualitatively reduced angular anisotropy in the reconstruction, better map-model correspondence (q-score/CC_mask_: 0.46/0.69 filtered, 0.44/0.62 unfiltered), and visually improved density maps (**Figure 3D,E**).

**Figure 3.**
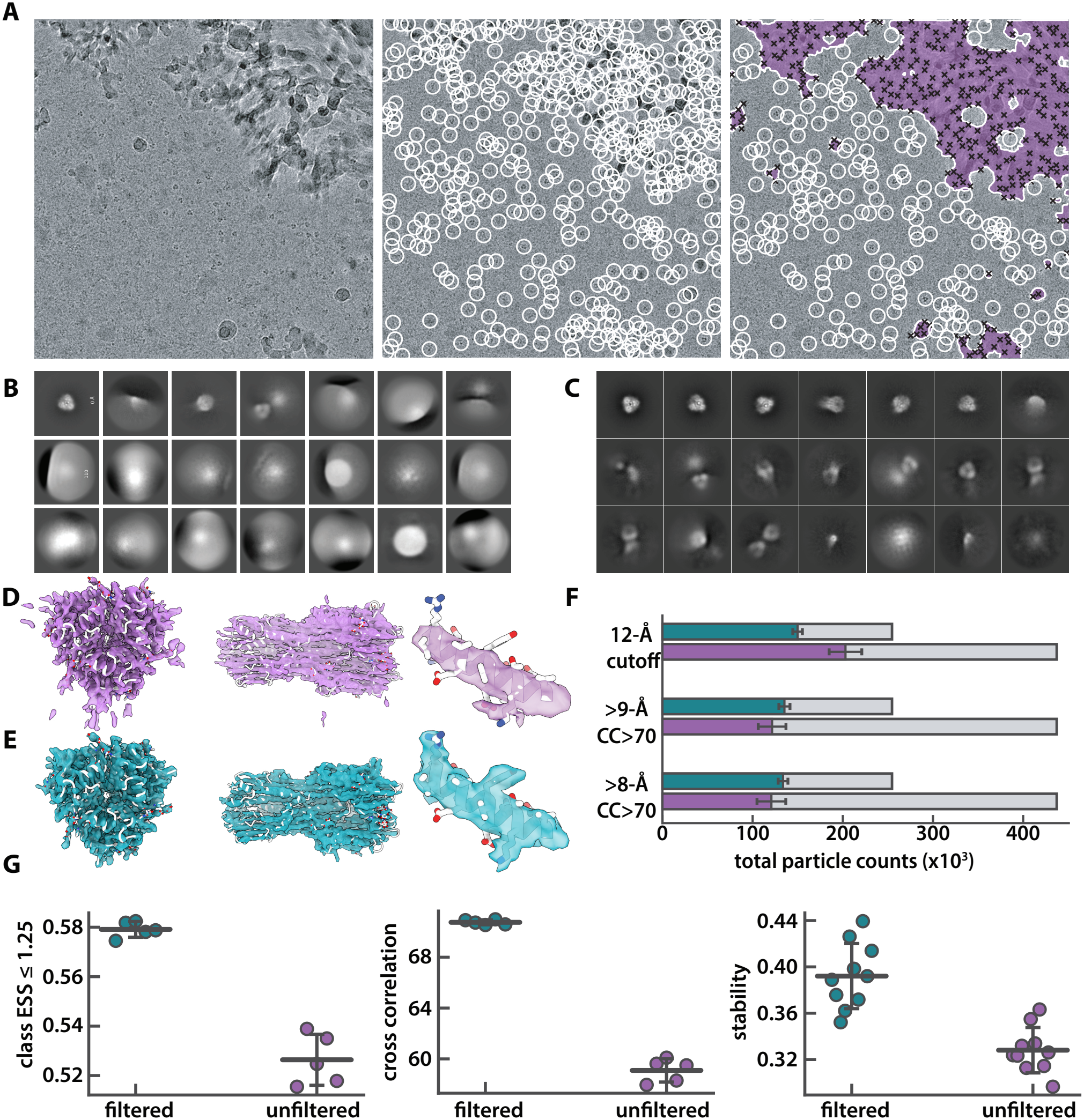
Micrograph-level particle curation improves 2D classification and 3D density map reconstruction. **(A)** Representative micrograph (left), with particle picks (white circles) shown before curation (middle) and after excluding pick locations (black X) that overlapped with a masked low-quality region (magenta, right). **(B,C)** Representative 2D class averages from removed contaminated picks (B) and retained target-like picks (C). **(D,E)** 3D reconstructions from the unfiltered (D) and filtered (E) particle stacks, shown as full maps (left), orthogonal views (middle), and representative alpha-helical segment (right). Maps overlaid on atomic model (PDB: 6WXB), shown in ribbon or stick representation. **(F)** Total input particles (grey) and target-like retained particles (colored) under three 2D classification retention rules of increasing stringency: 12 Å only, CC > 70 with 9 Å, and CC > 70 with 8 Å. Error bars mark standard deviations across five replicate 2D classification jobs. **(G)** Per-job 2D classification quality metrics for filtered and unfiltered replicates including fraction of particles with class effective sample size (ESS) ≤ 1.25, mean particle-to-class cross-correlation, and matched-class stability across replicates.

We next quantified the effect of filtering on particle retention and 2D-classification behavior by performing five independent 2D-classification replicates on the filtered and unfiltered particle stacks, using identical settings (**Figure 3F,G**). In a size-matched 254,612-particle comparison, filtering increased the mean fraction of particles assigned to automatically retained HAt classes from 45% to 61% and significantly increased the mean retained particle count from 115,608 to 154,309 (p<0.01, exact permutation test), indicating that the gain was not simply a consequence of input stack size. In the full-input comparison, the larger unfiltered stack retained more particles under permissive class-selection criteria (202,961 vs 149,860), but this advantage diminished as the criteria were tightened, with the filtered particle stack retaining more HAt particles than the unfiltered stack at high class-selection stringency (**Figure 3F**). Moreover, across replicate classifications, particles in the filtered stack showed higher best-class assignment confidence, lower assignment ambiguity, higher particle-to-class cross-correlation, and greater run-to-run stability than particles in the unfiltered stack (**Figure 3G**). Thus, without filtering, the particles retained by 2D classification were assigned less confidently and less reproducibly, consistent with a higher proportion of incorrect class assignments and contaminant-associated images entering retained HAt-like classes.

### Micrograph-level filtering facilitates structural analysis of a highly heterogeneous dataset

To determine whether cryoFILTER preserves structural heterogeneity within a particle stack, rather than simply enriching a dominant particle population, we applied it to EMPIAR-13232, a highly heterogeneous dataset derived from an *E. coli* lysate that contains 70S, 50S, and 30S ribosomes, GroEL, and flagella, together with substantial contamination (May *et al*. 2026). *Ab-initio* reconstruction from unfiltered and filtered particle stacks derived from identical initial particle picks showed a direct effect of contamination on the recovery of these structures (**Figure 4A–C**). In the unfiltered particle stack, *ab-initio* classification yielded a 70S class and an apparently mixed 70S/50S population, and a flagella reconstruction exhibiting prominent artifactual density (**Figure 4B,C**). By contrast, the filtered particles yielded three structurally distinct ribosomal classes, including a well-resolved 50S subunit, and a reconstruction of flagella with substantially reduced artifactual density (**Figure 4B,C**).

**Figure 4.**
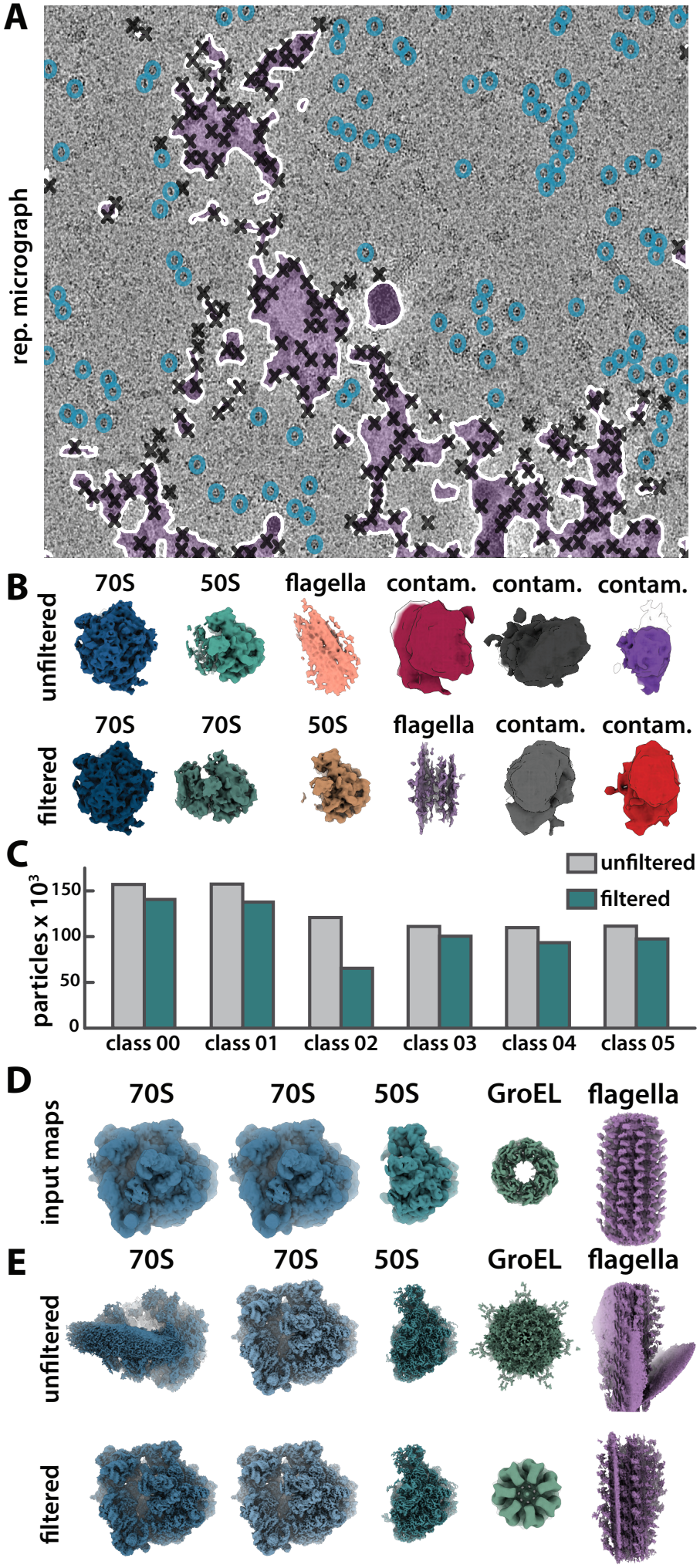
CryoFILTER improves 3D classification and suppresses contaminant-derived density. **(A)** Representative motion-corrected micrograph with cryoFILTER segmentation where purple regions are excluded from particle extraction. **(B)** *Ab-initio* reconstructions from unfiltered (*top*) and cryoFILTER-curated (*bottom*) particles derived from the same initial picks. **(C)** Particle populations assigned to the classes shown in B. **(D)** 3D templates used for heterogeneous refinement of 70S, 50S, GroEL, and flagella particles. **(E)** Heterogeneous refinement reconstructions obtained from unfiltered and cryoFILTER-curated particles, as indicated, using identical templates and refinement parameters. Flagella maps are displayed at two thirds of their original scale for visualization.

We next asked whether the effects of contamination extended beyond classification and into heterogeneous refinement. Using four unique input templates corresponding to ribosomal 70S and 50S subunits, GroEL, and flagella assemblies, refinement of the unfiltered particles resulted in prominent defects in density maps of GroEL, flagella, and one 70S class, whereas a second 70S and a 50S density map were comparatively artifact-free (**Figure 4E**). Notably, these artifacts emerged despite refinement against the correct structural reference template. In the filtered condition, all five maps were well resolved, as assessed by map-to-map FSC metrics (Afonine *et al*. 2018) comparing these reconstructions to previously reported maps or models of these complexes (**Supplementary Figure 8**).

### CryoFILTER predictions reveal under-labeling in ‘ground-truth’ training masks

When visually inspecting cryoFILTER assignments, we regularly observed regions of micrographs assigned a high contamination probability by cryoFILTER that were unlabeled in the original ground-truth masks (Sanchez-Garcia *et al*. 2020), despite exhibiting features that an expert microscopist would likely assign as contamination (**Supplementary Figure 9**). We therefore developed a user-friendly graphical user interface (GUI) to reannotate contaminated regions and merge them with the original masks, producing hybrid ground-truth labels (**Supplementary Figure 10, 11A**, see Methods). Retraining cryoFILTER under identical conditions on the hybrid masks improved segmentation performance on held-out validation micrographs, with the strongest gain in false-negative area (paired bootstrap, 10,000 resamples; p = 0.018), indicating that the revised labels primarily corrected missed contamination (**Supplementary Figure 11B**). Notably, this fine-tuning procedure allows users to annotate a subset of their micrographs and fine-tune cryoFILTER to better identify dataset-specific features (**Supplementary Figure 10**).

### Real and Fourier-space signals discriminate unique forms of contamination

A binary cryoFILTER mask defines where contamination is present, but not the type of contamination. To recover this information, we trained a lightweight subtype classifier that operates only within cryoFILTER masks and assigns detected contamination to support (*e.g*., carbon or gold), crystalline ice, aggregate, or ethane. The classifier combines frozen cryoFILTER decoder features with real-space intensity, Fourier-domain and geometric descriptors, and uses a hierarchical logistic-regression framework to separate the four contamination subtypes (**Figure 5A-C**). Patch-level probabilities are softly aggregated within connected contamination components, producing coherent subtype maps and paired confidence maps rather than independent local patch calls (**Figure 5D**).

**Figure 5.**
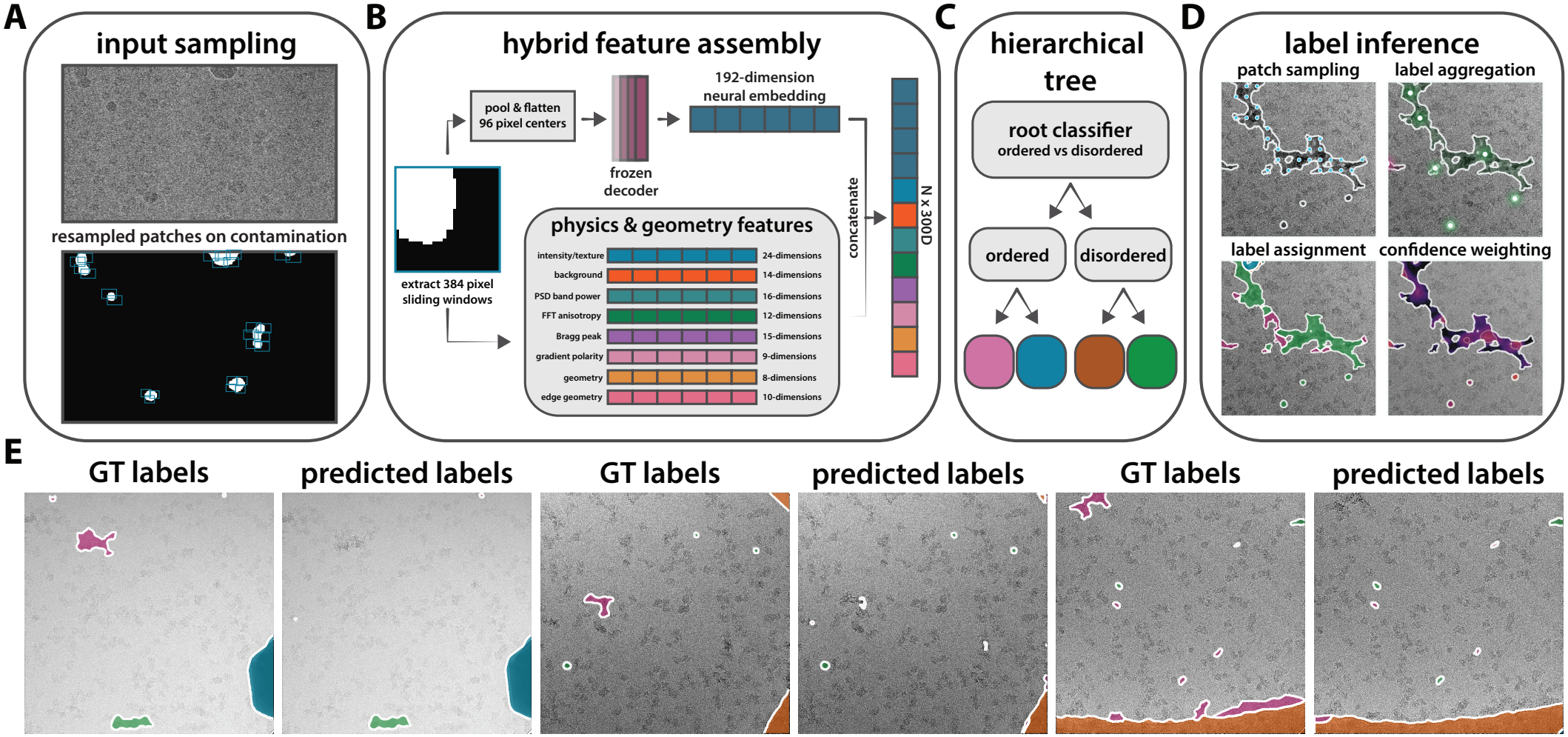
Contamination subtype classification from cryoFILTER-captured masks. **(A-D)** Schematic depiction of cryoFILTER’s subtype classification method. (A) The subtype classifier samples patches from cryoFILTER contamination masks and evaluates downsampled regions within the captured contamination area. (B) For each sampled patch, frozen decoder features are combined with physical and geometric descriptors, including real-space intensity, background statistics, Fourier/ PSD band power, FFT anisotropy, Bragg peak features, gradient polarity, local geometry, and edge/corner proximity. (C) The resulting hybrid feature vector is passed to a hierarchical logistic-regression tree that first separates ordered from disordered contamination and then resolves the four final subtype labels: aggregate (pink), crystalline ice (blue), carbon (brown), and ethane (green) contamination. (D) Patch-level subtype probabilities are aggregated within connected contamination components to generate a dense subtype prediction and per-pixel confidence map. **(E)** Representative validation examples comparing ground-truth subtype labels with model predictions. Colored overlays denote contamination subtypes (pink: aggreate; green: ethane; brown: support; blue: crystalline); white outlines mark component boundaries.

On held-out validation micrographs with expert-curated subtype labels generated using cryoFILTER’s GUI annotation tool, the classifier achieved strong overall subtype performance, with carbon and crystalline ice forming the most stable classes and ethane detected with high precision; aggregate was less well resolved likely due to its variable morphology and overlap with thin ethane contamination or support-associated material (**Figure 5E, Supplementary Figure 12**).

## DISCUSSION

Here, we developed cryoFILTER to integrate real- and reciprocal-space information for spatially selective micrograph curation. Previous approaches have demonstrated the utility of either local contamination segmentation or Fourier-informed assessment of whole-micrograph quality (Xu and Ando 2024; He and Bartesaghi 2026; Sanchez-Garcia *et al*. 2020; Eldar *et al*. 2022). MicrographCleaner and related methods identify compromised regions within an image (Sanchez-Garcia *et al*. 2020; Eldar *et al*. 2022), whereas Miffi (Xu and Ando 2024) and prismPYP (He and Bartesaghi 2026) showed that reciprocal-space information provides complementary information for whole-micrograph classification. However, these approaches leave an important gap. Whole-micrograph filtering cannot preserve clean regions within partially contaminated images, while local segmentation has not taken advantage of the spectral features that can distinguish contamination whose real-space appearance is ambiguous. CryoFILTER combines these two ideas, allowing both local morphology and reciprocal-space signatures to contribute to contamination detection at the scale relevant to particle exclusion (**Supplementary Figure 13**).

Why, then, have real- and reciprocal-space features not previously been integrated at this scale? Power spectra are most readily interpreted over large image areas, where ordered or anisotropic signals are reinforced across many pixels. Partitioning a micrograph into local patches reduces the amount of signal contributing to each Fourier component and broadens spectral features, making many of the signatures apparent in a full-micrograph power spectrum substantially more difficult to resolve locally. Rather than requiring the network to interpret the complete patch-local spectrum, cryoFILTER concentrates reciprocal-space information into four annular frequency ranges selected for their ability to distinguish contamination from clean ice. Pooling signal within these maximally informative bands increases the robustness of weak local spectral features while discarding frequencies that contribute little to discrimination. Consistent with this design, Fourier-derived inputs improved contamination discrimination (**Figure 2, Supplementary Figures 1-5**). Thus, reciprocal-space information remains useful for local segmentation when its representation is matched to the spatial scale of the problem.

We posit that the upstream curation afforded by cryoFILTER will become increasingly important as single-particle processing moves toward more automated workflows (Tegunov and Cramer 2019; Stabrin *et al*. 2020; Mendez *et al*. 2023; Marchán Torres *et al*. 2026). Whereas it is often assumed that poor or incorrect particle picks will be removed during subsequent classification, our results instead show that contaminant-associated picks can persist through both 2D and 3D classifications, as well as more advanced machine-learning based methods such as cryoDRGN (**Figure 3-4, Supplementary Figure 7**) (Zhong *et al*. 2021; Kinman *et al*. 2023), and that these errors influence the particle populations that are ultimately recovered. Removing this signal at the stage of particle selection reduces the burden placed on downstream classification and limits the propagation of errors introduced during picking. Moreover, filtering particles at the micrograph level increased the reproducibility of particle assignments across otherwise equivalent processing runs. Upstream curation may therefore improve not only reconstruction quality, but also the reproducibility of increasingly automated processing pipelines (Li *et al*. 2020; Bouvette *et al*. 2022; Fan *et al*. 2024). We expect this will be particularly important for heterogeneous specimens (Souza *et al*. 2026; May *et al*. 2026), where contaminant-associated picks can suppress the separation of less abundant structural populations before they can be identified. To facilitate broad use of cryoFILTER, in addition to the standalone tool that simply modifies STAR files for use in most cryoEM processing suites (*e.g*., RELION), we also implemented methods to interface with the cryoSPARC tools API, which allows for nearly seamless interaction of cryoFILTER into cryoSPARC (**Supplementary Figure 10**, see Methods).

We additionally note that by assigning detected regions to physical contamination classes, cryoFILTER maps both where image quality is compromised and the likely source of that contamination. Accumulated across micrographs, holes, grid squares, or preparation conditions, these predictions could provide a quantitative description of the defects limiting a dataset and directly inform optimization of vitrification, grid preparation, specimen concentration, and data-collection strategy. In this way, contamination typing extends cryoFILTER beyond particle exclusion by connecting image defects to the experimental conditions that produce them. The speed of cryoFILTER (∼5 seconds/micrograph/ GPU) further makes this information compatible with feedback during data acquisition. Because inference can proceed on newly motion-corrected micrographs while the microscope continues collecting, contamination frequency and type could be accumulated across acquired images and used to inform subsequent image targeting, even within the same session. For example, micrographs within one beam-image-shift group could be evaluated during the following stage move, allowing later holes or grid regions to be prioritized according to the contamination observed in previously acquired images. This concept builds on a growing trend toward automated cryoEM workflows in which image-derived information guides processing and acquisition decisions (Tegunov and Cramer 2019; Stabrin *et al*. 2020; Mendez *et al*. 2023; Fan *et al*. 2024; Marchán Torres *et al*. 2026). CryoFILTER could provide a complementary high-magnification feedback signal within such workflows by reporting not only whether a targeted region is compromised, but also the spatial extent and likely physical source of the contamination. More broadly, we expect that such implementations will move contamination curation from a downstream filtering step toward a feedback loop connecting specimen preparation, data acquisition, and structure determination.

## METHODS

### Datasets, split design, and evaluation scope

All training and evaluation were performed on micrographs drawn from 18 EMPIAR datasets (**Supplementary Table 2**). Metadata were defined at the micrograph level in a global manifest of 540 micrographs, with native pixel sizes spanning 0.3185–1.35 Å/px. The manifest was partitioned into a dataset-stratified split yielding 368 training micrographs across 12 datasets (EMPIAR-10005, 10028, 10033, 10049, 10075, 10090, 10093, 10099, 10175, 10203, 10205, and 10217) and 172 held-out micrographs across 6 datasets (EMPIAR-10061, 10077, 10081, 10097, 10168, and 10190) (Zhu *et al*. 2018; Wong *et al*. 2014; Vorländer *et al*. 2018; Thompson *et al*. 2019; Tan *et al*. 2017; Shakeel *et al*. 2016; Schoebel *et al*. 2017; Ru *et al*. 2015; Noble *et al*. 2018; Neumann *et al*. 2016; Liao *et al*. 2013; Lee and MacKinnon 2017; Koning *et al*. 2016; Jin *et al*. 2017; Ho *et al*. 2018; Eng *et al*. 2018; Bartesaghi *et al*. 2015). Stratification was performed at the dataset level such that the held-out split contained entirely unseen datasets.

Ground-truth contamination masks used for model training were drawn using cryoFILTER’s annotation GUI with expert curation. MicrographCleaner-derived masks (Sanchez-Garcia *et al*. 2020) were retained for 418 of 540 micrographs, and re-annotated cryoFILTER-derived masks were used for 122 micrographs following manual inspection. All statistical comparisons and reported evaluation metrics were computed against the original, uncorrected MicrographCleaner-derived masks; the publicly released model weights were trained on the hybrid reannotated mask set.

Before training, annotation masks were curated to remove very small, isolated labels. Annotated pixels were grouped into contiguous contamination regions, with pixels considered connected if they touched along an edge or at a corner. Regions smaller than 50 pixels at the 2.0 Å/px working resolution were discarded, and gaps within the remaining regions were filled if they were smaller than 100 pixels.

### Input preprocessing and physical-scale normalization

All micrographs were loaded as two-dimensional float32 images and intensity-normalized by clipping at the 0.25^th^ and 99.75^th^ percentiles and linearly rescaling from zero to one. This wide-percentile clipping preserves the full dynamic range of typical cryoEM micrographs, including both clean-ice and contaminated regions, without saturation from outlier pixels.

All data were adaptively downsampled using Fourier-domain resampling to a target of 2.0 Å/px for both training and inference. Model training and inference were performed on 256 × 256 patches extracted with a stride of 96 pixels, and full-micrograph probability maps were reconstructed by averaging predictions across overlapping regions using Tukey-windowed blending (Harris 1978).

### Frequency-band PSD channels

For models incorporating frequency-domain information, four physically defined Fourier-band power spectral density (PSD) channels were computed from the local micrograph content and stacked with the real-space image to form a five-channel model input. Thus, each Fourier band was retained as an independent input channel, preserving band-specific sensitivity, which we hypothesized would allow the model to learn band-selective spatial patterns directly.

Band boundaries were selected by measuring how well patch-local PSD power distinguished contaminated from clean regions at 2.0 Å/px, using balanced sampling across the training set, and retaining the top-ranked non-overlapping annular bands by Cohen’s d (Cohen 2013). The four selected bands span features from roughly 4 to 30 Å: 0.03–0.05 Å^−1^ (20–33 Å), sensitive to large-scale variation in carbon and ice; 0.09–0.11 Å^−1^ (9–11 Å), to differences in ice and carbon texture; 0.14–0.16 Å^−1^ (6–7 Å), to finer texture; and 0.22–0.24 Å^−1^ (4.2–4.5 Å), near Nyquist, sensitive to sharp edges and other high-frequency features. The enrichment of each contamination type across these bands is shown in **Supplementary Figure 1**.

For each 256 × 256 patch, the PSD was computed patch-locally rather than at the full-image level. Each patch was windowed, Fourier-transformed, and converted to a log-magnitude-squared power spectrum. A radial profile was then subtracted to reduce contributions from isotropic CTF structure (Mindell and Grigorieff 2003) and the resulting PSD was normalized by subtracting its median and dividing by its interquartile range. For each selected frequency band, Fourier pixels within the corresponding radial annulus were identified; the annulus was filled with the mean normalized band response, and non-band pixels were set to zero. These four PSD channels were concatenated with the real-space intensity channel to form the final five-channel model input (**Figure 1**).

### Model architecture and ablation design

CryoFILTER and all tested ablations used the same U-Net encoder–decoder backbone (Ronneberger *et al*. 2015). The encoder comprised four convolutional stages with channel widths of 64, 128, 256, and 512, each followed by 2 × 2 max pooling, yielding a 1024-channel bottleneck representation. For a 256 × 256 input patch, these four pooling operations reduced the bottleneck to a 16 × 16 spatial grid. The decoder used transposed-convolution upsampling with skip connections from the corresponding encoder stages (Ronneberger *et al*. 2015). Normalization was implemented with group normalization (Wu and He 2018) throughout the network, using at most eight groups per layer, and convolutional activations were performed by rectified linear unit (ReLU) (Nair and Hinton 2010). Decoder blocks additionally included dropout with probability 0.1 (Srivastava *et al*. 2014). Models were trained for up to 200 epochs (**Supplementary Figure 3**). Every five epochs the precision-recall curve (PR-AUC) was computed on full-micrograph predictions for the held-out datasets, pooled over pixels. The checkpoint with the highest PR-AUC was kept. Architecture, loss, and inference settings were fixed, and the same selection rule was applied to every ablation variant.

When attention was enabled, the bottleneck was processed by a two-layer, eight-head Transformer encoder (Vaswani *et al*. 2017) operating on the 16 × 16 spatial grid, with learned positional encoding (Dosovitskiy *et al*. 2021), GELU-activated feed-forward sublayers (Hendrycks and Gimpel 2023), layer normalization (LayerNorm), dropout of 0.1, and a residual connection. When attention was removed, this module was replaced by two additional 1024-channel convolutional blocks rather than by a null operation.

The ablation comparison was designed such that the PSD input and bottleneck attention were varied independently. The four models comprised a combined five-channel input (real-space image plus four Fourier-band PSD channels) model with global attention, a single-channel image-only model with global attention, a five-channel model with a convolution-only bottleneck, and a single-channel image-only convolutional baseline. All other model and training parameters, including optimizer, normalization, target pixel size, loss definition, and training schedule, were held fixed across the comparison.

### Training scheme and data augmentation

All models were trained from scratch with a fixed random seed of 42 using AdamW optimization (Loshchilov and Hutter 2019) with a learning rate of 2 × 10^−5^ and weight decay of 0.01. Training proceeded for up to 200 epochs using mixed-precision execution (Micikevicius *et al*. 2018) with gradient clipping at a maximum norm of 1.0 (Pascanu *et al*. 2013). The learning rate followed a linear warmup phase followed by cosine decay (Loshchilov and Hutter 2017). Training runs used full-micrograph overlapping-patch training rather than ground-truth-biased random patch sampling. In each epoch, up to 64 patches were extracted per micrograph at 62.5% overlap, and all available training micrographs were used. Data augmentation consisted of random horizontal or vertical flips, and random k × 90° rotations.

### Loss function and edge-aware supervision

The training objective combined a dice loss on sigmoid probabilities to optimize region overlap (Milletari *et al*. 2016), a focal loss on raw logits to emphasize difficult and underrepresented pixels (Lin *et al*. 2017) and an edge penalty (**Figure 1**):

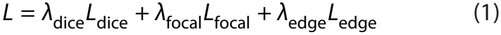

with *λ*_dice_ = 2.0, *λ*_focal_ = 1.0, and *λ*_edge_ = 0.3, determined empirically by optimizing training performance. The focal loss is defined as:

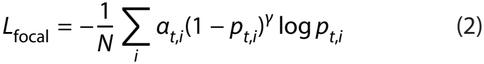

where *p*_*t,i*_ is the predicted probability of the true class at pixel *i, γ* down-weights well-classified pixels, and *α* balances contaminated against background pixels. The values of *γ* and *α* were set as recommended (Lin *et al*. 2017) (*γ* = 2.0 and *α* = 0.25).

The edge penalty discouraged confident false-positive predictions in clean regions adjacent to strong image edges:

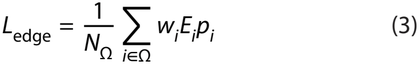

where *p*_*i*_ is the predicted contamination probability, *E*_*i*_ is a normalized Sobel edge-magnitude map computed from the real-space channel (Freeman 2012), Ω is the negative mask after an effective 16-pixel erosion at working resolution, *N*_*Ω*_ is the number of pixels in Ω, and *w*_*i*_ is a Tukey weight (Harris 1978) that tapers the penalty toward the boundary of Ω to avoid sharp border effects.

### Stitched validation and checkpoint selection

Every five epochs, the model was run on full micrographs from the held-out validation datasets as described below to assess current performance. The primary metric was PR-AUC computed over pixels pooled across micrographs (Saito and Rehmsmeier 2015). AUROC (Fawcett 2006) and recall at fixed false-positive area caps were recorded as secondary diagnostics. The checkpoint with the highest PR-AUC was used for all downstream analyses. Training stopped after 12 validation cycles without improvement, with a minimum of 80 epochs (Prechelt 1998). Every ablation variant used the same procedure.

### Inference

During inference, micrographs were evaluated by sliding-window prediction using 256 × 256 patches with 160-pixel overlap. Boundary patches were handled by reflect padding, and overlapping predictions were fused with Tukey-windowed blending using a 16-pixel edge taper. Adaptive downsampling to 2.0 Å/px was applied during inference using Fourier-domain resampling in the same manner as during training, and probability maps were upsampled back to native image size when required for visualization or downstream analysis. Contaminated-region probability was computed by applying a sigmoid to the single bad-region logit output by the network. Standard outputs included per-micrograph probability maps, binary masks, optional MRC exports, and inference metadata. A higher-quality inference profile (overlap = 192 pixels, test-time augmentation × 4) is additionally supported.

For downstream particle filtering, per-micrograph contamination probability maps were converted into exclusion masks, defined by a default threshold probability value of p = 0.71. Postprocessing of these maps removed connected components smaller than 40 pixels, and filled holes up to 40 pixels. Particles were excluded when the pick center lay within 100-Å of the final contamination mask, by default (**Figure 3A-C**).

### Contamination typing

For each micrograph, patch centers were sampled on a dense grid inside connected and previously detected contamination components. During training, candidate patches were required to have at least 70% subtype-label purity in a 64-pixel central window to reduce ambiguity from mixed-label boundaries. The final model used 384-pixel patches with a 96-pixel central embedding region. Up to 16 training patches per image per subtype were sampled where available, yielding 8,704 training patches from 368 training micrographs and a held-out validation probe set of 3,340 patches from 172 validation micrographs.

Each sampled patch was represented by a 300-dimensional feature vector combining frozen learned features with physics-derived descriptors (**Figure 5B**). Learned features were extracted from the frozen cryoFILTER pre-output decoder feature maps. Additional features included central-patch intensity and texture statistics, connected-component geometry, anisotropic Fourier signals, Bragg-like Fourier responses, background-reference contrast features, gradient-polarity features, and edge/corner geometry features. Fourier features were computed within the same four spatial-frequency bands used during segmentation training.

Patch-level subtype probabilities were predicted using a hierarchical logistic-regression classifier (**Figure 5C**). The root binary classifier separated ordered contamination, such as crystalline ice and aggregate, from non-ordered contamination such as edge/carbon and diffuse ethane. Within the ordered branch, a second binary classifier separated crystalline ice from aggregate contamination, while within the non-ordered branch, a third classifier separated edge/carbon from diffuse ethane contamination. Each binary classifier applied standard scaling followed by logistic regression with balanced class weights, a maximum of 2,000 iterations, and a fixed random seed. Final four-class probabilities were obtained by multiplying branch probabilities by the corresponding conditional within-branch probability and renormalizing.

Aggregate and ethane contamination remained the most frequently confused classes, so the final classifier included an additional specialist classifier trained to distinguish only these two types (Hinton *et al*. 2015). This expert was applied when aggregate and ethane contaminations were the top two competing classes, their summed probability exceeded 0.52, and their probability margin was at most 0.22. The pair-expert probability was blended with the hierarchical classifier at a weight of 0.68. A secondary rescue classifier using 512-pixel patches with a 128-pixel central embedding region further refined low-margin aggregate calls, with boundary-aware blending to avoid over-correction near mask edges (**Figure 5C, Supplementary Figure 12**).

To convert patch predictions into a dense subtype map, the trained classifier was evaluated on a grid of patch centers inside the captured contamination mask with a 16-pixel stride (**Figure 5D**). Patch probabilities were spatially aggregated using Gaussian weights with σ = 48 pixels, constrained within each connected contamination component to prevent subtype evidence from mixing across disconnected mask regions. The final subtype label at each captured pixel was assigned as the maximum-probability class, with the highest probability subclass retained as a per-pixel confidence score. Edge/corner carbon rescue rules were applied to raise carbon probability for mask components contacting image borders or corners when carbon probability was plausible and the crystalline margin was small: edge rescue operated within 28 px of the image border with minimum carbon probability 0.16, maximum crystalline margin 0.30, and boost factor 1.45; corner rescue operated within 32 px of the border and 64 px of a corner with minimum carbon probability 0.12, maximum crystalline margin 0.35, and boost factor 1.75.

The contamination classifier was evaluated against expert-corrected validation labels. Evaluation was restricted to typed contamination pixels captured by the upstream binary mask. The final subtype classifier scored 18,440,384 captured pixels from 158 validation micrographs and achieved captured-pixel accuracy of 0.801, balanced accuracy of 0.807, and macro F1 of 0.767 (**Supplementary Table 1, Supplementary Figure 12**).

### Evaluation framework and statistical reporting

Final model comparison used metrics designed to reflect the low-false-positive operating regime relevant to downstream particle picking. The two primary ranking metrics were stitched PR-AUC and low-false-positive coverage AUC over the 0–2% false-positive range (AUC0–2), defined as the normalized area under the recall-versus-false-positive curve restricted to the interval where false-positive contamination of clean ice is most consequential for particle picking (McClish 1989; Dodd and Pepe 2003). Recall at 2% false positives served as a complementary point estimate along with other common segmentation metrics such as intersection of the union (*IoU = TP / (TP + FP + FN)*), false-positive rate, and false-negative rates (**Supplementary Figure 5**). Binary masks were generated by thresholding contamination probabilities at 0.71, chosen to give 95% precision on the validation data.

### Per-image binary-mask summaries

Binary masks were derived from stitched probability maps at the validation-selected manuscript threshold or user-specified deployment threshold with postprocessing as described above. IoU was computed at the fixed manuscript threshold for fixed-threshold comparisons; per-image optimal-threshold summaries were retained only as diagnostics where explicitly labeled (Jaccard 1912; Müller *et al*. 2022). False-positive area was defined as the fraction of ground-truth-negative pixels labeled as contamination; false-negative area as the fraction of ground-truth-positive pixels missed. Edge false-positive rate was the false-positive fraction restricted to pixels within the outer 10% of the image extent in both dimensions.

### Probability-map quality metrics

Two probability-space diagnostics evaluated model output quality independently of threshold choice. Soft IoU was computed as the ratio of soft true-positive mass to the sum of soft false-positive, soft false-negative, and soft true-positive masses, where each pixel’s contribution is weighted by the predicted probability rather than binarized. This metric rewards well-calibrated continuous predictions and is sensitive to false-positive probability mass accumulating in clean regions even below the operating threshold. High-confidence interior false-positive burden was measured as the count and total area of connected blobs exceeding a fixed high-confidence probability threshold (p > 0.70) within the non-border interior of the image.

### Statistical reporting

To compare the full model with each ablation, we computed the difference in each metric between the two models for every validation micrograph. Differences were signed so that positive values always favor the full model (**Supplementary Figure 5B**). Significance was assessed with two-sided exact sign tests, excluding ties (Dixon and Mood 1946), and error bars show 95% confidence intervals from bootstrap resampling of micrographs (Efron 1979). Pooled AUC0–2 values were compared using paired bootstrap tests (Efron 1979). For all tests, P values were corrected for the three ablation comparisons using the Holm method (Holm 1979).

### Annotation, fine-tuning, and user interface

cryoFILTER can be run through a local browser-based application, or command-line interface, that supports inference, particle filtering, annotation, and model fine-tuning. cryoFILTER is compatible with CryoSPARC (.cs) and RELION (.star) formats and is capable of running in parallel with CryoSPARC motion-correction jobs (on-the-fly, OTF). In the annotation interface, users draw and edit polygon contamination masks on micrographs, and sessions can be saved and resumed (**Supplementary Figure 10A**). Saved annotations can then be used to fine-tune the pretrained model on a new dataset and used subsequently. By default, annotated micrographs are split 70/30 into training and validation sets.

### Software environment and reproducibility

All training and inference were performed using Python 3.10, PyTorch 1.13.1, and CUDA 11.6, with additional dependencies including torchvision, NumPy, SciPy, and mrcfile. The complete environment specification, training launch scripts, and all code for model training, PSD generation, inference, and postprocessing are available at https://github.com/Under-Refinement/cryoFILTER and https://zenodo.org/records/22700873.

## CONTRIBUTIONS

R.C.M. conceived the project, designed and implemented cryoFILTER, including the browser-based application, and performed all model training and analyses, including the reannotation of the MicrographCleaner training masks with contamination-subtype labels. J.H.D. provided critical feedback on model design, implementation, and data analysis, and supervised and resourced the project. R.C.M. and J.H.D. made figures and wrote the manuscript.

## DATA AVAILABILITY

All micrographs used in this study are publicly available from the Electron Microscopy Public Image Archive (EMPIAR). Training data comprised 368 micrographs from 12 datasets (EMPIAR-10005, 10028, 10033, 10049, 10075, 10090, 10093, 10099, 10175, 10203, 10205, and 10217), and validation data comprised 172 micrographs from six held-out datasets (EMPIAR-10061, 10077, 10081, 10097, 10168, and 10190) (**Supplementary Table 2**) (Zhu *et al*. 2018; Wong *et al*. 2014; Vorländer *et al*. 2018; Thompson *et al*. 2019; Tan *et al*. 2017; Shakeel *et al*. 2016; Schoebel *et al*. 2017; Ru *et al*. 2015; Noble *et al*. 2018; Neumann *et al*. 2016; Liao *et al*. 2013; Lee and MacKinnon 2017; Koning *et al*. 2016; Jin *et al*. 2017; Ho *et al*. 2018; Eng *et al*. 2018; Bartesaghi *et al*. 2015). Original contamination masks for the training set were obtained from Sanchez-Garcia *et al*. (2020). Particle filtering and cryoDRGN analyses were performed on EMPIAR-10532.

## CODE AVAILABILITY

CryoFILTER is freely available at https://github.com/Under-Refinement/cryoFILTER under the GNU General Public License v3.0. The repository includes the browser-based application, command-line tools, annotation interface, fine-tuning workflow, and CryoSPARC and RELION integration. Trained weights for the contamination segmentation model and the contamination-subtype classifier are deposited at Zenodo (https://zenodo.org/records/22700873).

## ACKNOWLEDGEMENTS

The authors would like to thank Amy Tsai and Jackson Carrion for insightful discussions about the model design, and Amy Tsai, Gabriella S. Lopez-Perez, and Emily Kaminsky for testing cryoFILTER on their own datasets and providing feedback. We thank Ruben Sanchez-Garcia and colleagues for making the MicrographCleaner training data publicly available, and the depositors of the EMPIAR datasets used in this study. Model training and inference were performed using computational resources at the MIT Office of Research Computing and Data. R.C.M. received support from the MIT–Novo Nordisk Artificial Intelligence Postdoctoral Fellows Program. This work was supported by R01GM144542 and R35GM163924 (J.H.D.). ChatGPT (OpenAI) and Claude (Anthropic) were used in some elements of software implementation and debugging, as well as for grammatical and stylistic copy-editing; all scientific content was written, verified, and is the sole responsibility of the authors. Manuscript was typeset using mudbrick (https://github.com/Under-Refinement/mudbrick), developed by Robert C. Miller.

