## Supplementary Information for "Localizing and labeling contamination in electron micrographs with cryoFILTER"

1. Department of Biology
2. Computational and Systems Biology Graduate Program

Massachusetts Institute of Technology, Cambridge, Massachusetts, 02139, United States.

✉ rcm095@mit.edu, jhdavis@mit.edu

### SUPPLEMENTARY TABLES

| **Overall performance** | | | | | |
|---|---|---|---|---|---|
| **Model** | **Accuracy** | **Balanced accuracy** | **Macro F1** | **Scored pixels** | **Scored images** |
| Final subtype classifier | 0.80 [0.74, 0.85] | 0.81 [0.77, 0.84] | 0.77 [0.70, 0.82] | 18,440,384 | 158 |
| **Subtype performance** | | | | | |
| **Subtype** | **Precision** | **Recall** | **F1** | **GT pixels** | **Predicted pixels** |
| Carbon | 0.90 [0.80, 0.95] | 0.92 [0.86, 0.95] | 0.91 [0.84, 0.95] | 3,904,516 | 3,986,642 |
| Crystalline ice | 0.70 [0.48, 0.85] | 0.91 [0.82, 0.96] | 0.79 [0.62, 0.88] | 3,192,233 | 4,123,225 |
| Aggregate | 0.46 [0.29, 0.67] | 0.66 [0.58, 0.74] | 0.54 [0.39, 0.68] | 1,917,381 | 2,730,698 |
| Ethane / isolated | 0.93 [0.90, 0.95] | 0.75 [0.66, 0.83] | 0.83 [0.77, 0.88] | 9,426,254 | 7,599,819 |

**Supplementary Table 1. Final contamination-subtype classifier statistics.** Subtype classifier evaluation on validation labels for carbon, crystalline ice, aggregate, and ethane/isolated contamination. Metrics are reported for labeled contamination pixels captured by the corresponding cryoFILTER contamination mask, excluding unlabeled or uncaptured pixels. Point estimates are pooled over 18,440,384 scored pixels from 172 validation micrographs. Bracketed intervals are 95% confidence intervals from 10,000 validation-micrograph bootstrap resamples.

| **Category** | **Metric** | **Value** |
|---|---|---|
| Manifest | Total micrographs | 540 |
| Manifest | Total datasets | 18 |
| Manifest | Native pixel-size range | 0.3185-1.35 Å/px |
| Manifest | Finest-pixel dataset | 10061 (0.3185 Å/px) |
| Split | Training micrographs | 368 |
| Split | Training datasets | 12 |
| Split | Training EMPIAR IDs | 10005, 10028, 10033, 10049, 10075, 10090, 10093, 10099, 10175, 10203, 10205, 10217 |
| Split | Validation micrographs | 172 |
| Split | Validation datasets | 6 |
| Split | Validation EMPIAR IDs | 10061, 10077, 10081, 10097, 10168, 10190 |
| Adaptive scale | Target pixel size | 2.0 Å/px |
| Adaptive scale | Working patch size | 256 px |
| Adaptive scale | Working stride | 96 px |
| Adaptive scale | Patch field of view | 512 Å |
| Adaptive scale | Stride field of view | 192 Å |
| Adaptive scale | Downsample factor range | 6.28x to 1.48x across all data sets |
| Evaluation | Exact-matched internal ablation set | n = 172 validation micrographs |

**Supplementary Table 2.** Dataset manifest, split, adaptive-scale settings, and evaluation summary.

### SUPPLEMENTARY FIGURES

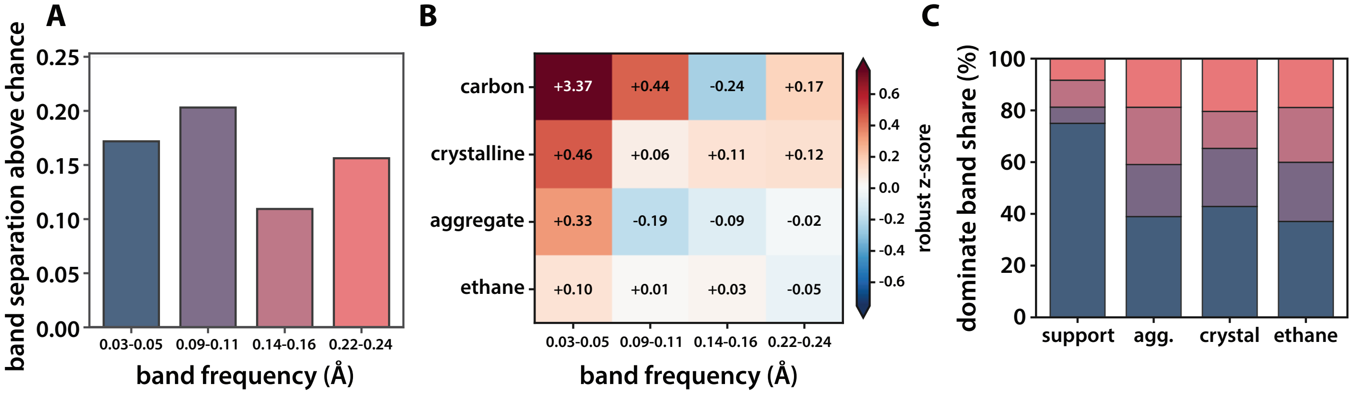


**Supplementary Figure 1. Fourier-band power-spectral characterization. (A)** Bar chart depicting separation of contaminated from clean pixels (AUC − 0.5) for each of the four non-overlapping annular frequency bands used by the model: 0.03–0.05 $Å^{-1}$ (blue), 0.09–0.11 $Å^{-1}$ (purple), 0.14–0.16 $Å^{-1}$ (pink), and 0.22–0.24 $Å^{-1}$ (salmon). Band scores were computed as the mean intensity within each annulus of the patch-local power spectrum (512 × 512 px patches, 160 px stride, 2.0 Å/px) and averaged over all patches covering a given pixel. **(B)** Heatmap of the mean robust z-score (see Methods) of enrichment relative to clean pixels for each contamination type, across the four Fourier frequency bands used by the model. **(C)** Stacked bar plot of the fraction of components assigned to each dominant band, per contamination type, where a given component’s dominant band is defined as the band corresponding to its maximum raw spectral power. Stacks are colored by band, as in A.

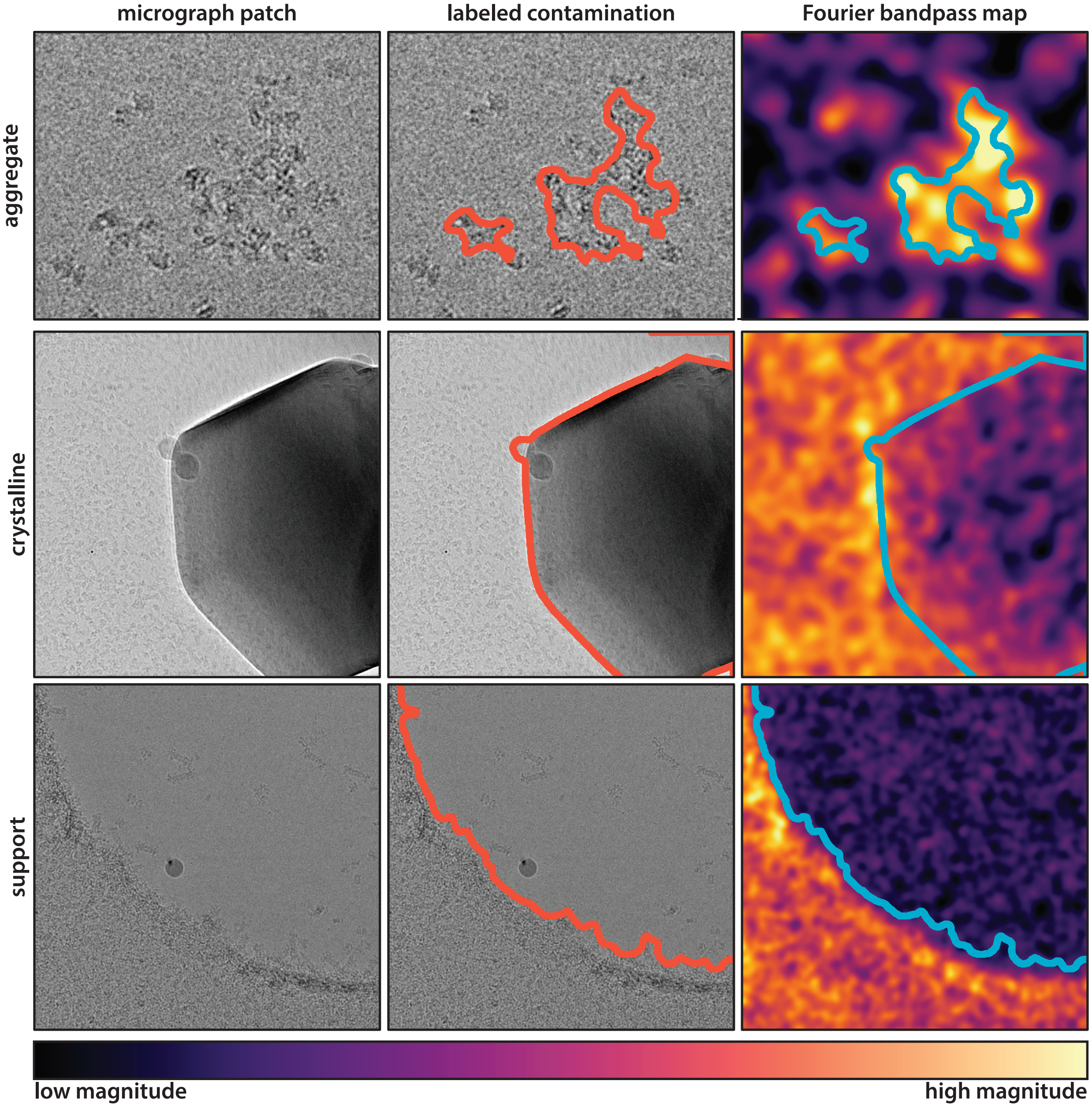


**Supplementary Figure 2. Signal in Fourier bandpass map colocalizes with contamination.** Columns show, left to right, a raw micrograph patch, the same patch with the manually labeled contamination boundary outlined in red, and a map of Fourier magnitude summed within each frequency band with the same boundary outlined in cyan. Rows show representative aggregate, crystalline, and support contamination.

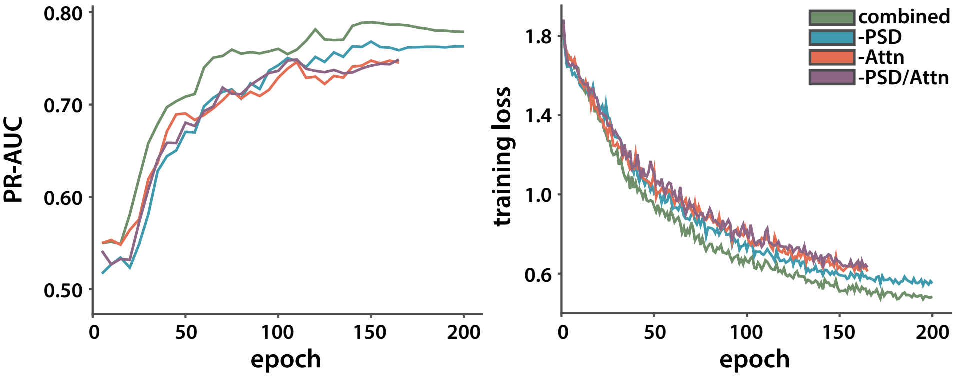


**Supplementary Figure 3. Training dynamics across the four ablation models. (A)** Validation area under the precision–recall curve (PR-AUC) plotted across training epochs for the combined model, the PSD ablation, the attention ablation, and the joint ablation. **(B)** Training loss plotted as a function of epoch for the same models. All models were trained under matched optimization settings.

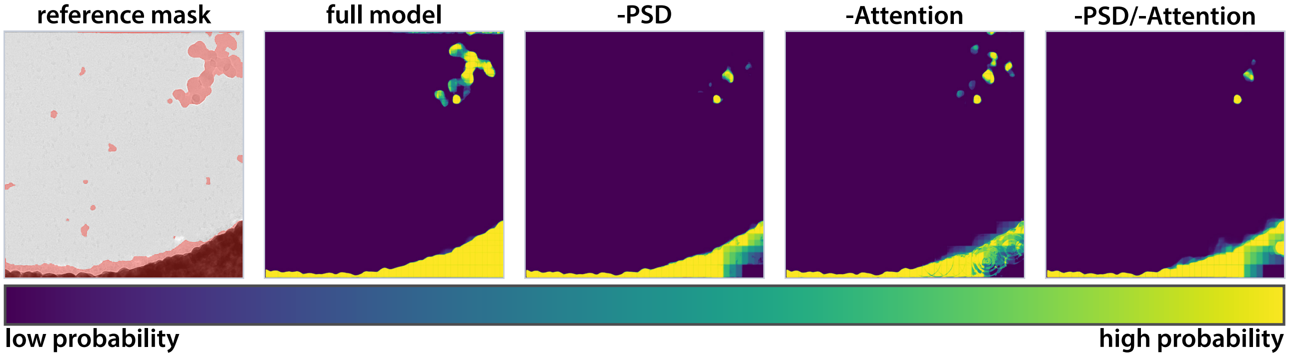


**Supplementary Figure 4. Impact of model architecture on visual assessment of model performance.** Left to right: raw micrograph with ground-truth mask, full-model prediction, PSD-ablated model, attention-ablated model, and joint PSD-and-attention-ablated model. All model outputs are shown as contamination probability maps.

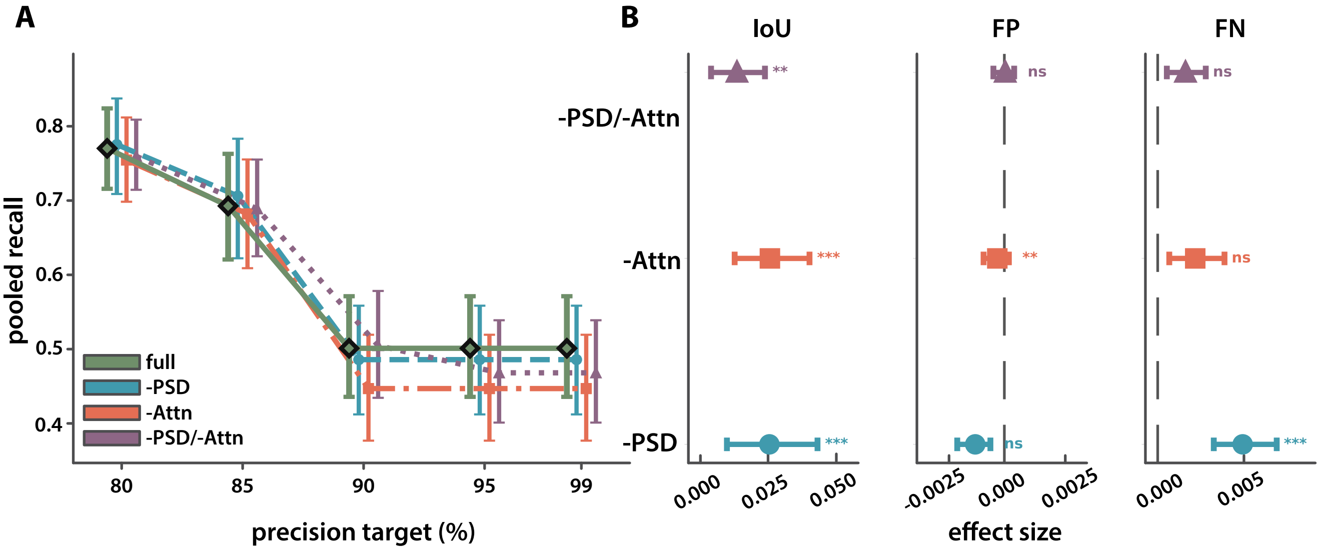


**Supplementary Figure 5. Impact of model architecture on quantitative metrics of segmentation performance.** **(A)** Pooled recall evaluated on held-out validation datasets at five precision targets (80%, 85%, 90%, 95% and 99%) for four model variants (see key). For each model and precision target, the decision threshold was selected independently as the threshold that maximized this recall value while maintaining precision at or above the target. If no threshold met the target precision, the threshold achieving the maximum attainable precision was used. Recall was evaluated on 172 micrographs from six validation EMPIAR datasets (10077, $n = 27$; 10081, $n = 17$; 10097, $n = 33$; 10168, $n = 13$; and 10190, $n = 60$, and 10061, $n = 22$). Error bars indicate 95% bootstrap confidence intervals ($n = 5,000$ image-level resamples processed in chunks of 250). **(B)** Paired per-image effects of ablating PSD and/or attention, evaluated at each model’s independently calibrated 95%-precision operating threshold. IoU is plotted as combined model minus ablation, whereas false-positive fraction and false-negative fraction are plotted as ablation minus combined model. Points indicate bootstrap means and error bars indicate 95% confidence intervals. Significance, marked as ns, $p \geq 0.05$; $p < 0.05$, *; $p < 0.01$, **; $p < 0.001$, ***, was assessed using two-sided paired sign tests with Holm correction (Holm 2026) across the three ablated models compared to the full model, colored as in (A).

**excluded particles**

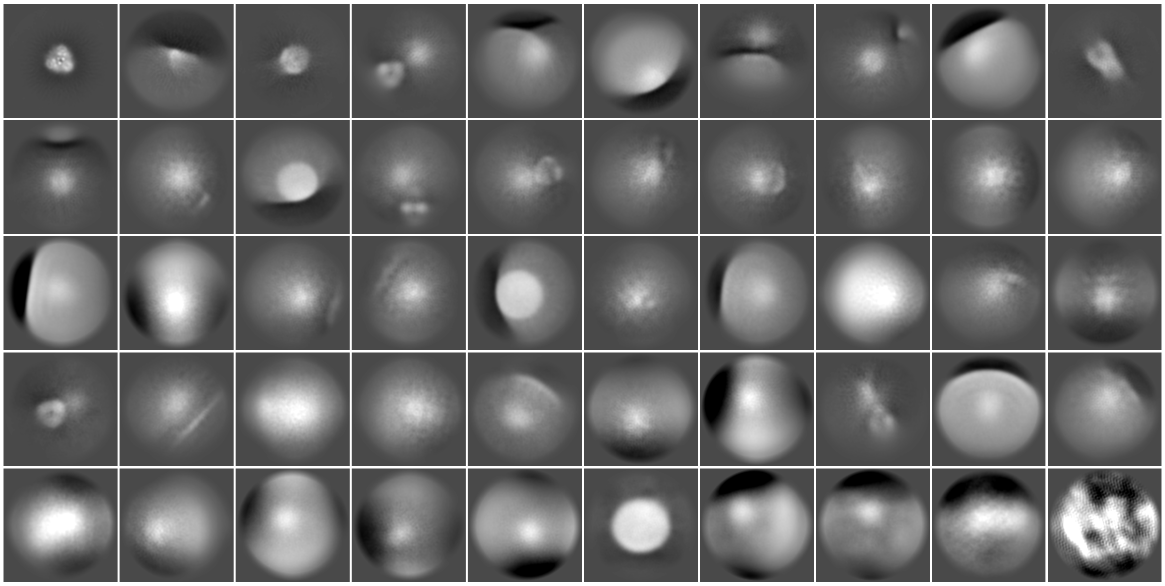

**included particles**

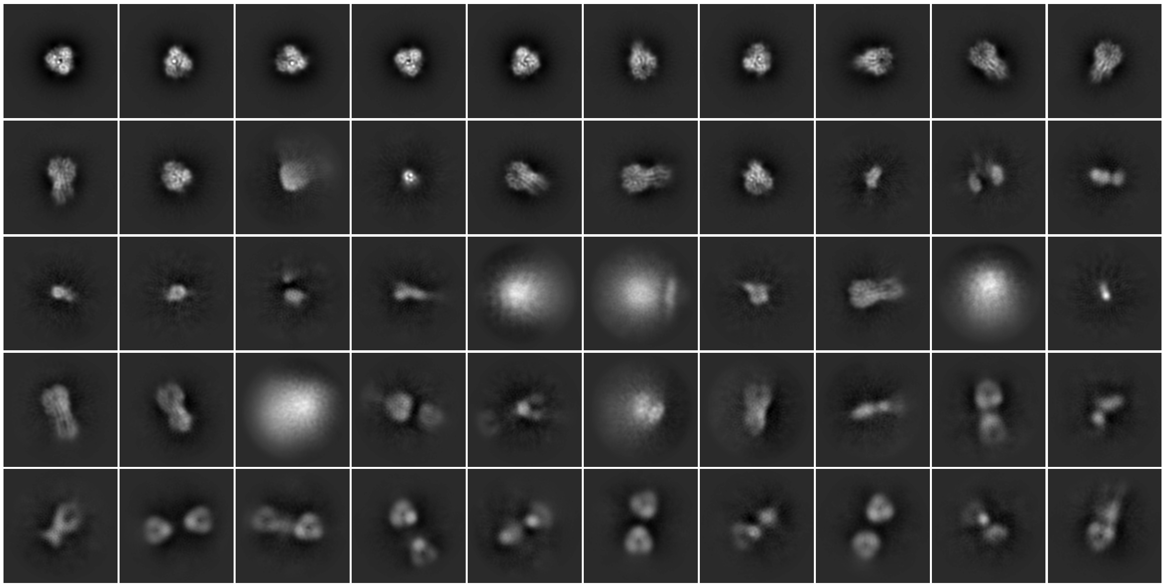

**Supplementary Figure 6. CryoFILTER preferentially excludes picks that perform poorly in 2D classification.** 2D class averages of excluded (top) and included (bottom) particles following cryoFILTER contamination removal and particle filtering of 493k blob picked particles from EMPIAR 10532. A total of 238k particles were removed (48%) and 255k particles retained (52%) from initial picks.

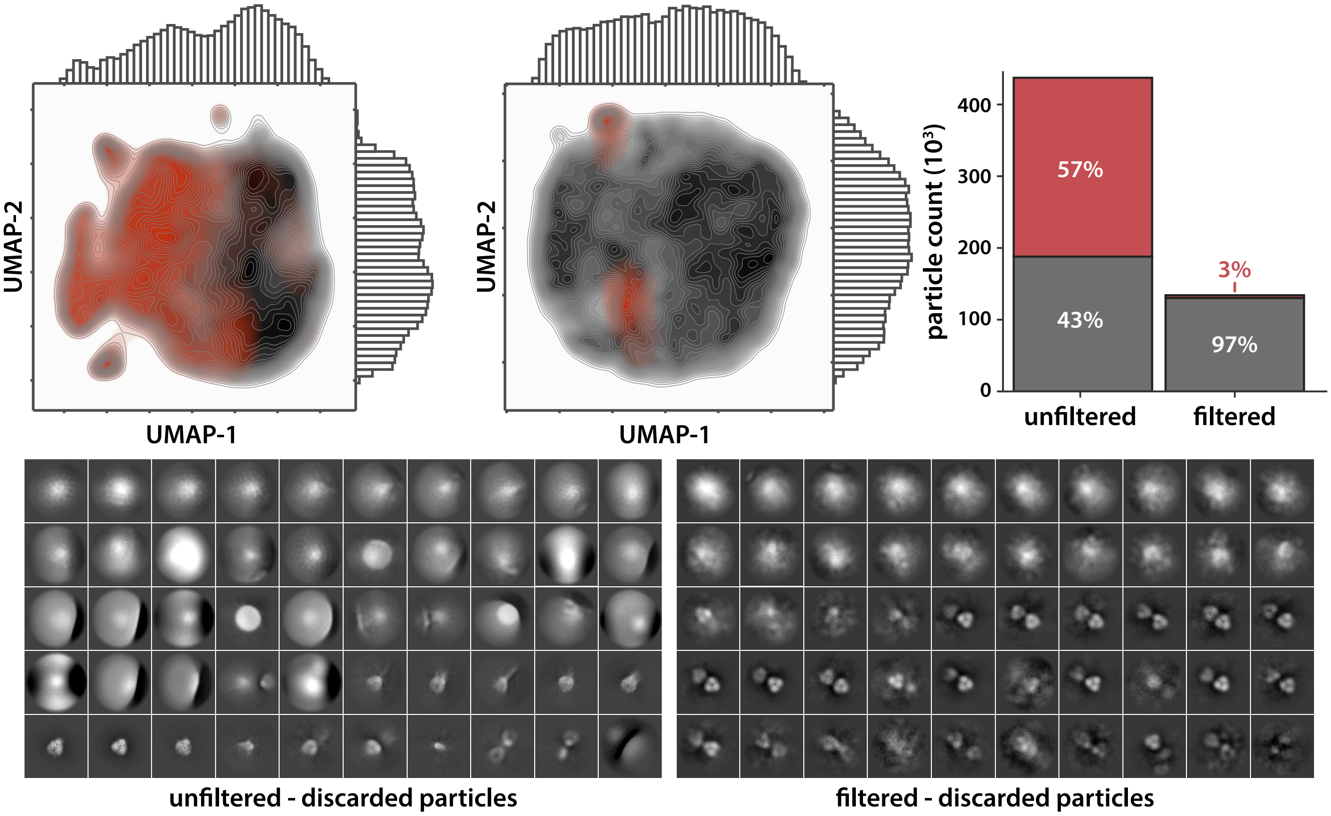



**Supplementary Figure 7. Comparison of cryoDRGN latent spaces of unfiltered and filtered particle stacks.** CryoDRGN latent-space comparison of unfiltered and filtered particle stacks from EMPIAR-10532. Contour plots depict cryoDRGN 8D latent space projected using UMAP (McInnes *et al.* 2020), with marginal distributions shown as bar charts. The original blob-picked particle stack (left) and the filtered stack obtained after excluding particles whose centers fell within half of a particle-box width (220 pixels; 440-pixel box) of a predicted contamination mask (middle) are shown; particles assigned to manually annotated junk regions are highlighted in red. The stacked bar plot (right) summarizes the numbers of particles retained (gray) and discarded as junk (red) following manual latent-space curation, showing a reduction in the discarded fraction from 57% in the unfiltered stack to 3% in the filtered stack. Particles discarded during cryoDRGN-based curation of each stack were subsequently subjected to 2D classification, with representative classes shown below.

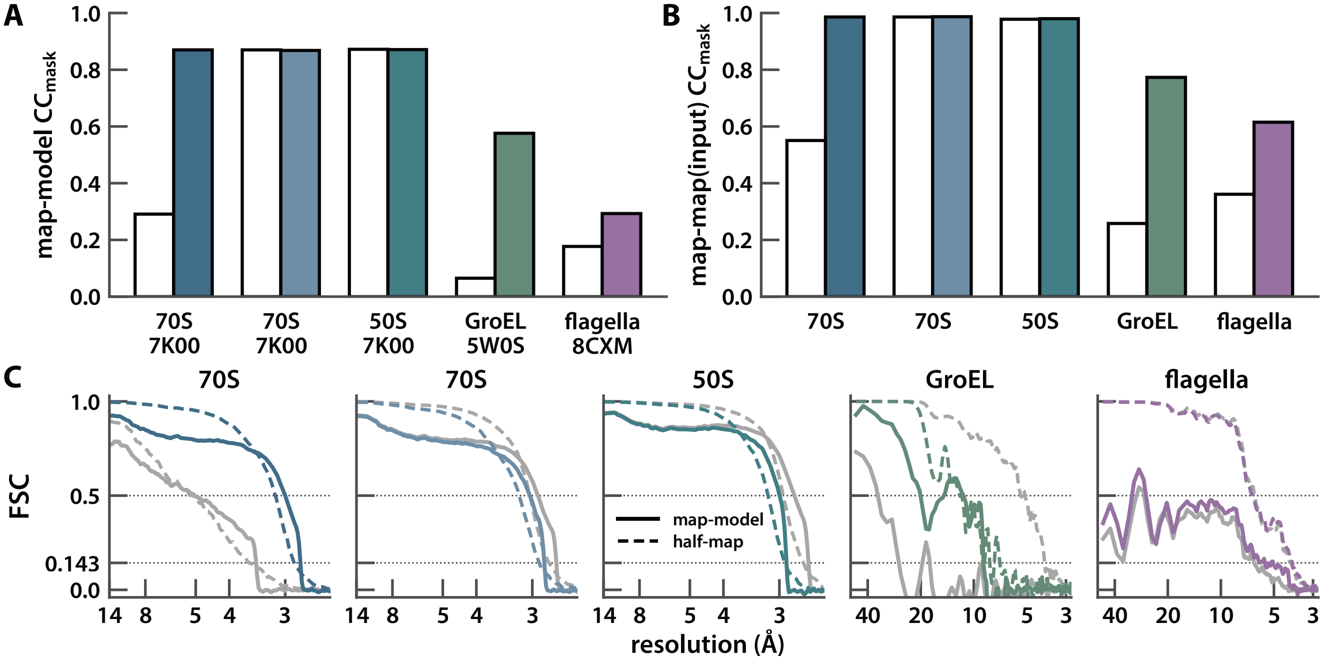


**Supplementary Figure 8. Map-to-model and map-to-map agreement of per-class reconstructions from unfiltered and filtered particles.** **(A)** Masked map-model correlation ($CC_{mask}$) for reconstructions from unfiltered (white) and filtered (color) particles. Reference models were 7K00 (Watson *et al.* 2020) for both 70S classes and the 50S subunit, 5W0S (Roh *et al.* 2017) for GroEL, and the core of 8CXM (Kreutzberger *et al.* 2022) for the flagella filament. Each class was refined independently by homogeneous refinement in cryoSPARC (Punjani *et al.* 2017), and GroEL was refined with D7 symmetry. Models were rigid-body docked into each map using Phenix (Afonine *et al.* 2018), and $CC_{mask}$ was computed at 12 Å. **(B)** Masked map-to-map correlation between each reconstruction and the corresponding input map. Maps were aligned, resampled to a common 128-pixel grid, low-pass filtered to 12 Å and compared within a mask derived from the input map. Bars colored as in (A). **(C)** Map-model (solid) and half-map (dashed) Fourier shell correlation (FSC) for unfiltered (grey) and filtered (color) reconstructions. Both curves were computed within the same soft mask around the fitted model. Dotted lines mark the 0.143 half-map and 0.5 map-model thresholds. Resolution is plotted on a linear axis for ribosome classes and on a logarithmic axis for GroEL and flagella to show the range where each map has signal.

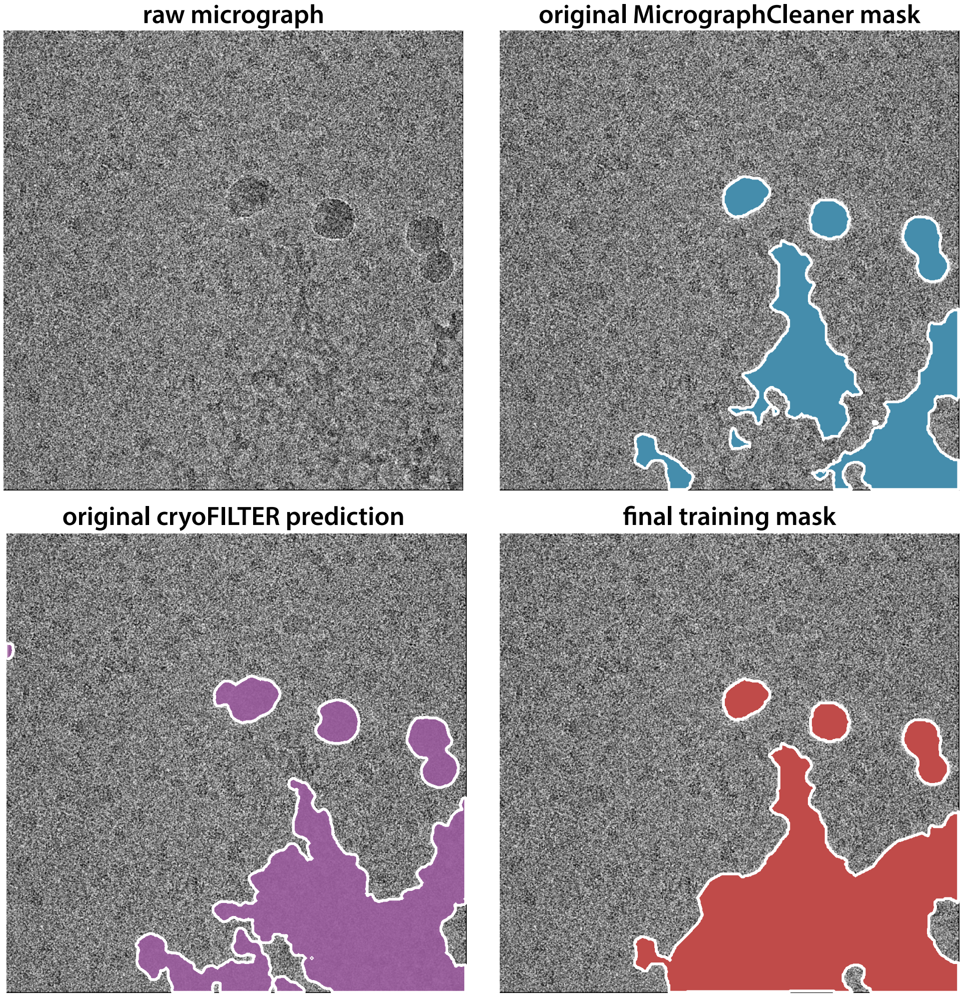


**Supplementary Figure 9. Hybrid mask construction guided by cryoFILTER predictions.** Representative raw micrographs original MicrographCleaner contamination masks, and cryoFILTER predictions, highlighting contamination that was under-labeled in the original masks but detected by cryoFILTER. These prediction-guided discrepancies were used to identify micrographs requiring additional annotation. Final hybrid training masks (bottom right) were generated by manually adding missing contamination regions using the cryoFILTER polygon-annotation GUI, as described in the Methods.

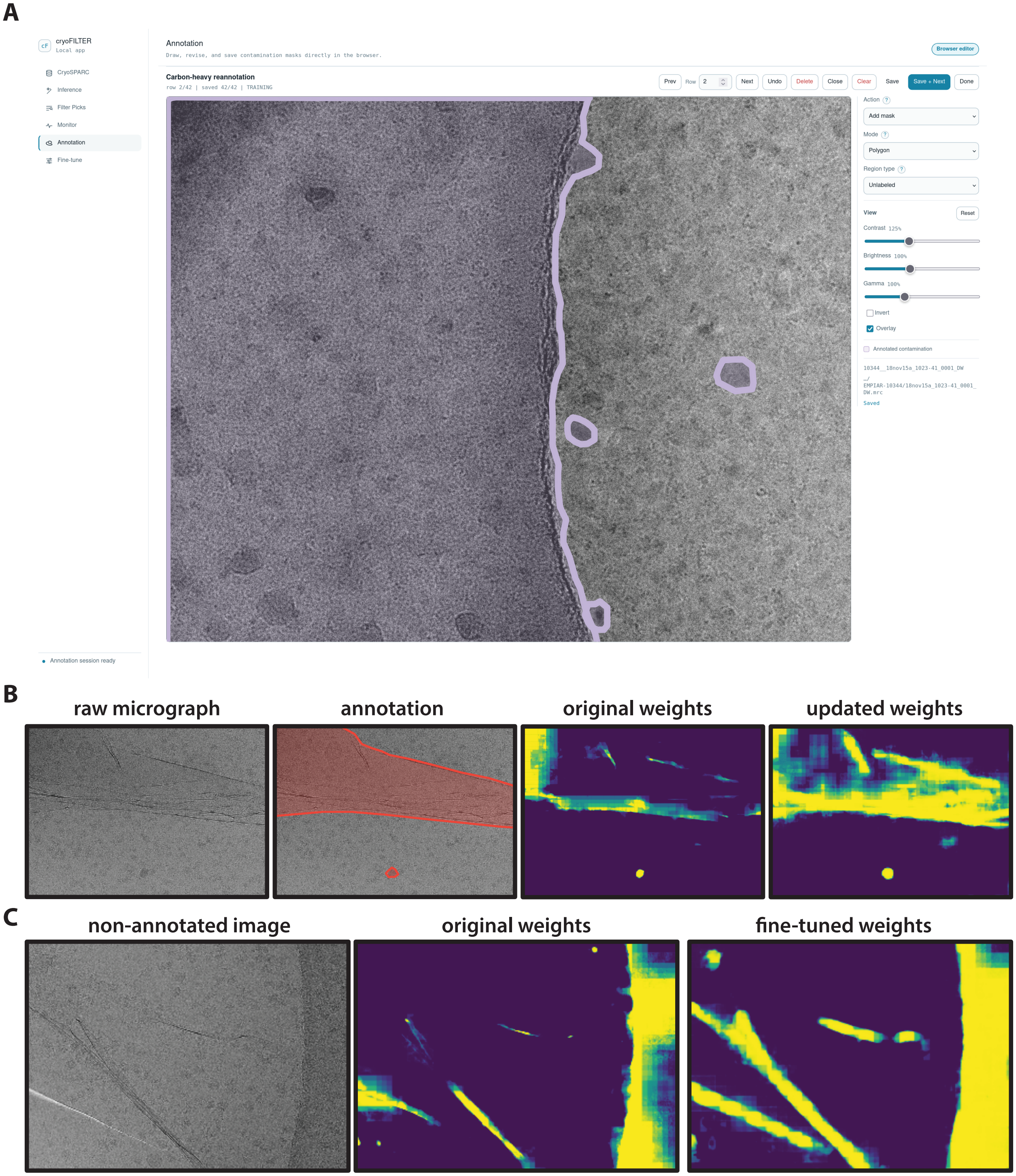


**Supplementary Figure 10. Browser-based annotation and dataset-specific fine-tuning in cryoFILTER.** **(A)** The cryoFILTER annotation interface, shown during polygon-based reannotation of a carbon-containing micrograph. Users draw, revise, and save contamination masks directly in the browser, with adjustable contrast, brightness, and gamma to aid visualization of contamination boundaries. Saved annotations can be resumed across sessions and used directly as training data for model fine-tuning. **(B)** Representative micrograph from an external-user dataset showing, left to right, the raw micrograph, manual annotation (red), and contamination probability maps predicted using the original and fine-tuned model weights. **(C)** Representative held-out micrograph (*i.e.*, not reannotated or used in fine-tuning) from the same external-user dataset, showing the raw micrograph and contamination probability maps generated using the original and fine-tuned weights (left to right).

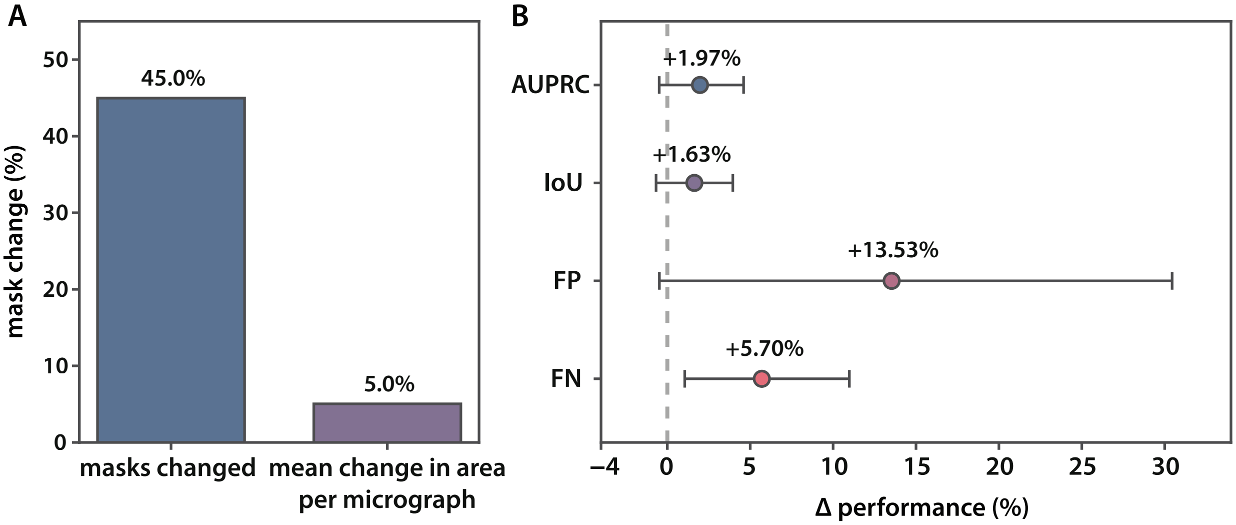


**Supplementary Figure 11. Manual reannotation of micrograph cleaner training masks and validation model comparison.** **(A)** Impact of mask revision after polygon-based manual reannotation of the MicrographCleaner training masks, depicted as a bar plot of number of changed masks and mean change in mask area. **(B)** Relative changes in held-out model performance after retraining with revised masks. Points show mean changes with 95% paired-bootstrap confidence intervals; positive values indicate improvement.

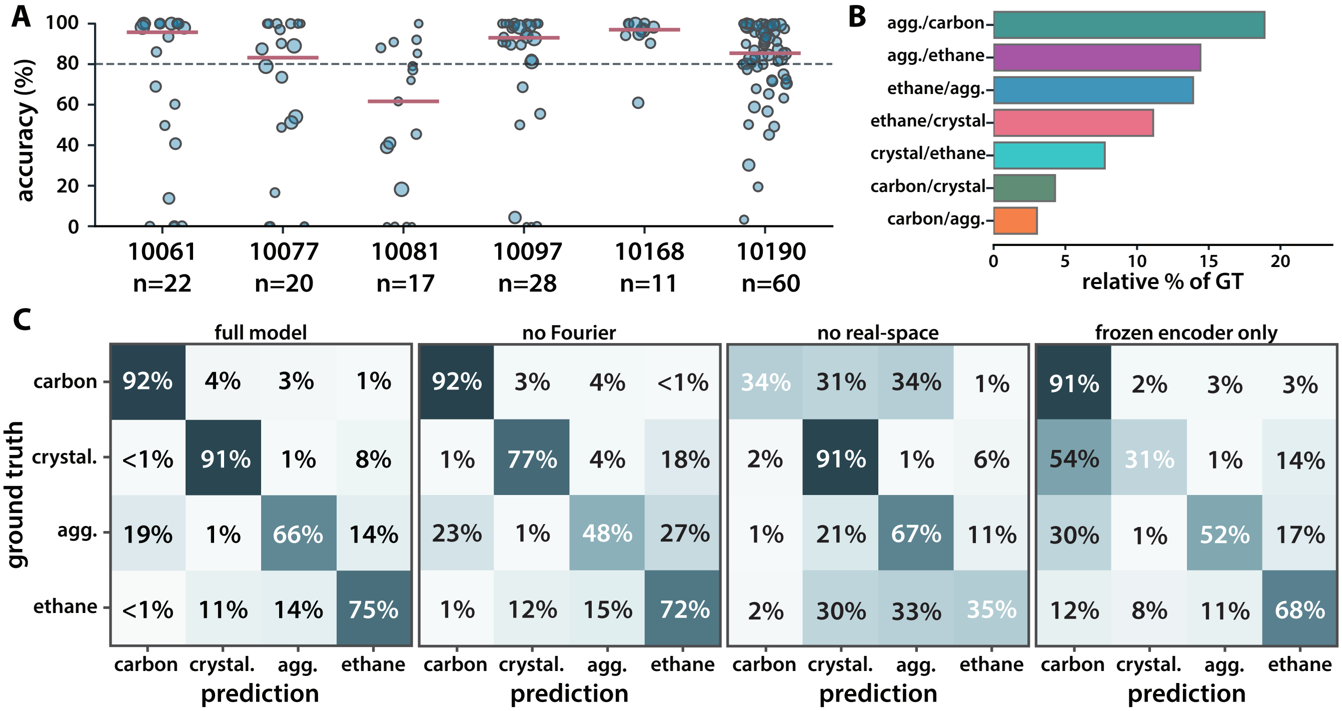


**Supplementary Figure 12. Contamination-subtype classifier performance on the expert-corrected validation set. (A)** Per-image captured-pixel accuracy, grouped by source EMPIAR dataset (n given per group); red bar marks the per-dataset median; global captured-pixel accuracy is 80.1%, as indicated by dashed line. **(B)** The seven largest misclassification pathways, each expressed as a percentage of that class of ground-truth captured pixels and ranked by magnitude. Labels indicate inferred contamination/labeled contamination **(C)** Row-normalized confusion matrices for the final classifier and three feature-ablated variants, all evaluated on an identical validation set. Ablations either zero one of the two input-channel groups fed to the frozen segmentation-model decoder (*No Fourier*: PSD channels zeroed, real-space channel retained; *No real-space*: real-space channel zeroed, PSD channels retained) or remove the handcrafted feature stack appended to the decoder embedding (*Frozen decoder only*: embedding alone). Classes: carbon (edge/carbon), crystalline (crystalline ice), agg. (aggregate), and ethane.

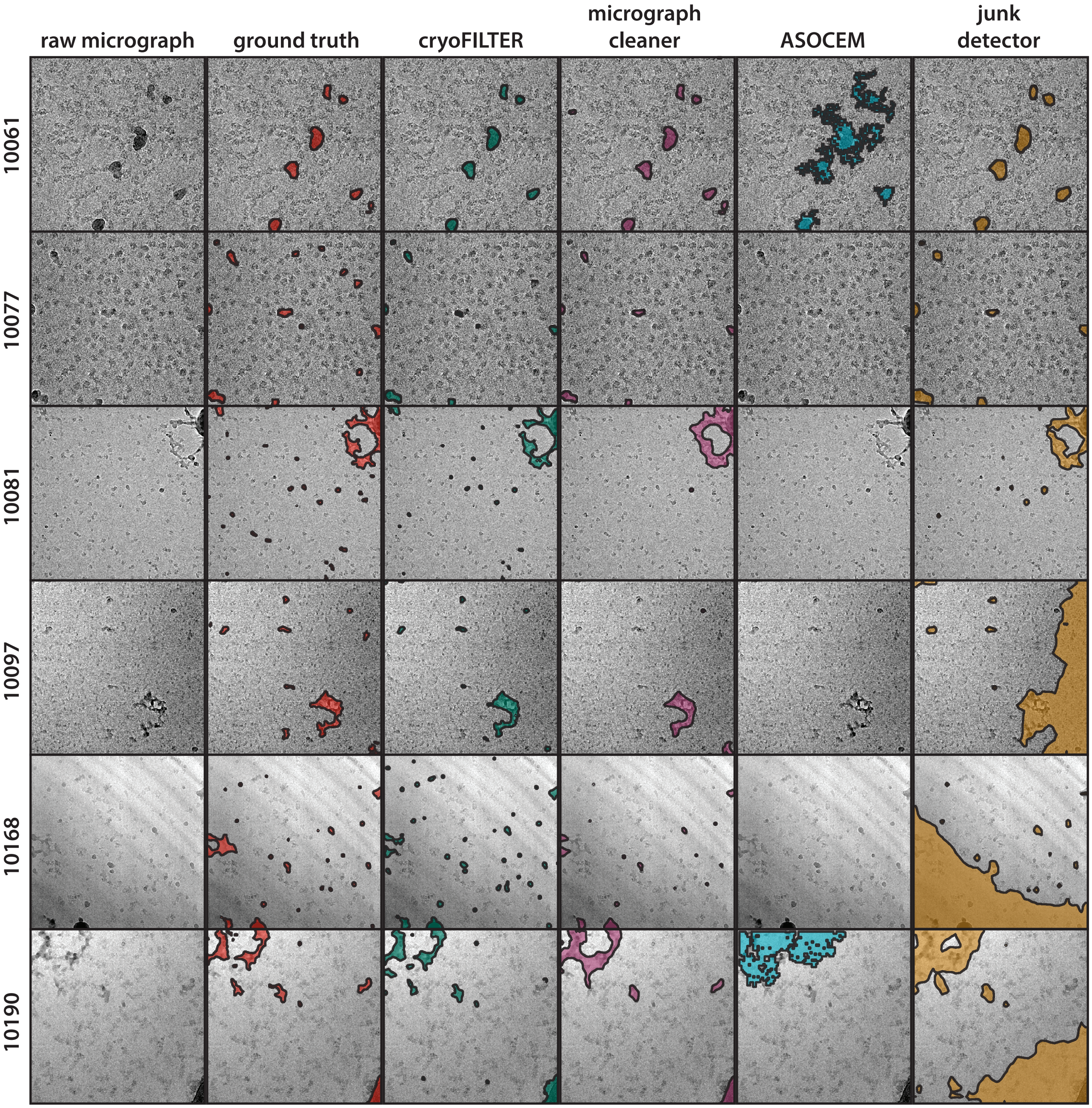


**Supplementary Figure 13. Qualitative comparison of cryoFILTER, MicrographCleaner, ASOCEM, and cryoSPARC’s Junk Detector across validation datasets.** Representative micrographs from six validation EMPIAR datasets excluded from cryoFILTER training and fine-tuning. Note that these images may have been included in training of other tools. Each row displays from left to right: the raw motion-corrected micrograph, the manually annotated ground-truth mask, and binary contamination masks predicted by cryoFILTER, MicrographCleaner (Sanchez-Garcia *et al.* 2020), ASOCEM (Eldar *et al.* 2022), and junk detector (Punjani *et al.* 2017, v5.0.7). Datasets shown are EMPIAR-10061, EMPIAR-10077, EMPIAR-10081, EMPIAR-10097, EMPIAR-10168, and EMPIAR-10190. CryoFILTER predictions were generated using default inference settings as described in the Methods. MicrographCleaner, ASOCEM, and cryoSPARC Junk Detector predictions are shown without additional postprocessing.
